# Graph-based comparison of flavivirus 3′-UTR structures identifies a reorganised topology in a neurological dengue isolate

**DOI:** 10.64898/2026.12.25.776739

**Authors:** Alex Childs, Jennifer Carney, Lucy Sarkies, James O’Hare, Harriet Reed, Alice L. Pyne, Allison German, René Rijnbrand, Tom Solomon, Janet M. Daly, Aditi N. Borkar

## Abstract

The orthoflavivirus 3′ untranslated region (3′-UTR) contains a complex network of conserved RNA structures that control replication, immune evasion, and host adaptation. Although individual structural elements have been extensively characterised, it remains unclear whether orthoflavivirus 3′-UTRs are organised into higher-order architectural states and if transitions between these states contribute to viral evolution. Here, using graph theory based topological analysis, we show that structurally diverse orthoflaviviruses occupy a limited number of discrete 3′-UTR topologies defined by their network architecture rather than nucleotide sequence. Comparative analysis of representative orthoflaviviruses identified lineage-associated architectural states, including a topology enriched among neurotropic orthoflaviviruses but absent from canonical dengue viruses. Unexpectedly, a pair of dengue virus type 2 isolates recovered from serum and cerebrospinal fluid during neurological dengue provided evidence for a natural transition between these states. Despite encoding identical proteins and differing by only two adjacent nucleotides within the 3′-UTR, the isolates adopted distinct higher-order RNA architectures. Structural analyses revealed remodelling of a canonical pseudoknot into an alternative configuration in the CSF isolate that reorganised long-range interactions across the 3′-UTR and generated a novel XRN1-resistant RNA species. This topological shift was accompanied by enhanced replication of the CSF isolate in human astrocytes, microglia, and neuronal cells. Together, these findings indicate that orthoflavivirus 3′-UTRs occupy discrete architectural states that can be traversed through minimal sequence change. More broadly, they identify higher-order RNA topology as an evolutionary layer of information within orthoflavivirus genomes, providing a mechanism by which substantial phenotypic variation can arise independently of changes in viral proteins.

**SIGNIFICANCE:** Graph-theoretical analysis of orthoflavivirus 3′-UTRs identifies a previously unrecognised architectural state enriched among neurotropic orthoflaviviruses. A clinical DENV2 CSF isolate independently converges on this architectural state through only two nucleotide substitutions in the 3′-UTR, remodelling RNA structure and altering sfRNA biogenesis and replication in neural cells.

## INTRODUCTION

The genus Orthoflavivirus comprises a diverse group of single-strnaded, positive-sense RNA viruses responsible for substantial human and veterinary diseases worldwide. Although traditionally categorised along a spectrum from neurotropic (e.g. West Nile virus (WNV), Japanese encephalitis virus (JEV)) to predominantly systemic or febrile pathogens (e.g. dengue viruses, (DENV)), it is now evident that many orthoflaviviruses possess substantial and clinically relevant neurovirulence potential (1, 2) and neurological presentations of DENV infection are increasingly recognised as a distinct clinical outcome(1, 3–6). Neurovirulence capacity is therefore distributed more widely across the genus than the conventional classification implies, which raises the question of which genomic determinants encode this phenotype.

Mounting evidence indicates that the 3’ untranslated region (UTR) of the orthoflavivirus genome is a critical regulatory element that influences virulence, host adaptation and tissue tropism through its secondary and tertiary structure (7). The most well-characterised mechanism linking 3′-UTR structure to pathogenesis involves generation of subgenomic flaviviral RNAs (sfRNA) (8). These non-coding RNAs arise when host 5′–3′ exoribonuclease XRN1 stalls at highly ordered structures termed XRN1-resistant RNAs (xrRNAs) within the 3′-UTR (9). sfRNA production is required for both cytopathic effect in cell culture and for neurovirulence in mice. WNV mutants deficient in sfRNA generation are highly attenuated and show significantly reduced lethality in mice (10, 11). In DENV, sfRNAs act as sponges for host factors, binding G3BP1, G3BP2 and CAPRIN1 to prevent translation of interferon-stimulated genes and interacting with TRIM25 to interfere with RIG-I-mediated interferon induction (12–14). The quantity and identity of sfRNA produced is also phenotypically consequential. Highly epidemic DENV2 strains accumulate more sfRNA with higher affinity for TRIM25, suppressing the innate immune response more effectively and supporting higher viral production and transmission (13). Mutations in xrRNA2 likewise mediate DENV adaptation between mosquito and human hosts (15). Human-adapted viruses predominantly produce long sfRNA1, which efficiently counters human interferon, whereas mosquito-adapted variants produce sfRNA3/4, which suppress human immunity less effectively and lowers fitness in human infections.

3′-UTR structure and interactions independent of sfRNAs also govern tissue tropism and host adaptation. The ZIKV 3′-UTR contains a bipartite binding site, comprising an AUAG motif and an AGAA tetraloop, for the host protein Musashi-1 (MSI1), which is highly expressed in neural progenitor cells and confers neurotropism (16, 17). Further, comparative analysis of yellow fever virus (YFV) vaccine strains provides an early indication that folding patterns themselves carry phenotypic information. Although 17DD is an attenuated vaccine strain, studies in mouse models have demonstrated residual neurovirulence in certain preparations. Interestingly, its 3′-UTR exhibits a mixed structural phenotype, with attenuation-associated folding in one region and wild-type-like folding in another, suggesting that an intermediate folding configuration corresponds to an intermediate virulence phenotype (18).

The mechanisms described in the above two paragraphs have each been localised to an individual structural element, consistent with a framework in which the 3′-UTR is described as a linear series of three autonomously folding domains (19) (**Supplementary Information 1**). Domain I contains variable sequences and four stem-loop structures (SL1-4); Domain II is moderately conserved and includes two dumbbell structures (DB1 and DB2); and Domain III harbours a small hairpin (sHP) and the 3′ stem-loop (3′-SL). Within this framework, comparison between viruses is performed by scoring the presence, copy number and order of individual motifs (20, 21), while tertiary contacts such as pseudoknots are treated as features internal to a single element rather than as interactions that organise the UTR as a whole (22–24). Whether inter-domain organisation is conserved, whether it differs systematically between flavivirus lineages, and whether such differences relate to neurovirulence capacity remain unresolved.

Graph-theoretical approaches provide a framework for representing complex biological systems as networks of interacting elements. Abstracting RNA secondary structure into graphs, in which structural features are represented as nodes and their relationships as edges, has been used to classify and catalogue RNA topologies independently of sequence (25–28) and have previously been applied to viral RNA. However, conventional tree graph representations of RNA secondary structure cannot adequately capture pseudoknots, in which base-pairing interactions between nucleotides create crossing connections between otherwise distinct structural elements. To overcome this limitation, dual graph representations have been developed to encode pseudoknot RNA structures (26, 27, 29), and coupling these with graph isomorphism searches enabled structure-based comparison of pseudoknot containing RNAs and the identification of conserved topological features (26, 30, 31). On this basis, graph topologies have been catalogued for viral regulatory elements including frameshifting elements and internal ribosome entry sites, and compared across virus families (32, 33). These analyses establish RNA topology as an informative descriptor of viral regulatory structure and show that a conserved function can be realised through more than one topology.

Here we adopt this representation tailored to the orthoflavivirus 3′-UTR, in which stem-loops and pseudoknots are defined as nodes and structural features connecting them, such as loops, are defined as edges. This abstraction captures the organisation of elements relative to one another, including how pseudoknot contacts are encoded, which conventional element-by-element annotation does not represent. We hypothesised that this approach would reveal conserved architectural states shared across otherwise divergent orthoflavivirus 3′-UTRs, and that such states would be associated with neurovirulence phenotype.

Using this framework to compare higher-order RNA topology across diverse orthoflavivirus lineages, we identify discrete topological states that broadly recapitulate established orthoflavivirus groupings despite being derived independently of nucleotide sequence information. Notably, a topology characterised by a dominant pseudoknot-associated architecture in xrRNA1 region, described as PK5 in our framework, recurs in neurotropic orthoflaviviruses but is absent from canonical dengue viruses. We then examined paired serum-derived and cerebrospinal fluid-derived DENV serotype 2 isolates obtained from a patient with neurological dengue. Two adjacent nucleotide substitutions within the 3′-UTR of the CSF-derived isolate remodelled a canonical DENV pseudoknot interaction in xRNA1 into a PK5 architecture, shifting the CSF-derived RNA towards a non-canonical topological state. This shift altered XRN1 susceptibility and sfRNA biogenesis, and enhanced replication of the CSF isolate in neural cells. Together, these findings suggest that orthoflavivirus 3′-UTRs occupy distinct architectural states and that transitions between these states may contribute to viral adaptation associated with neurological disease.

## RESULTS

### Graph-based representation reveals distinct topological states of the orthoflavivirus 3’-UTRs

To compare the global 3′-UTR structures across orthoflaviviruses, graph-theory based representations (34) (**Supplementary Information 2)** were generated for 24 reference orthoflaviviruses (**Supplementary Information 3)** and quantified using eigenvector centrality metrics calculated for structurally homologous and architecturally equivalent pseudoknot elements (**Supplementary Information 1**) across this reference dataset.

3’-UTRs were ordered by hierarchical clustering of their eigenvector centrality to place viruses with similar profiles adjacent to one another profiles (**Figure 1**a). This ordering identified several distinct topological groups that broadly recapitulated established orthoflavivirus lineages despite being derived independently of nucleotide sequence information. Canonical DENV1-4 viruses shared a common profile characterised by prominent contributions from PK3 and PK4, corresponding to the pseudoknots located within the duplicated dumbbell regions. This dengue-associated topology was distinct from that observed in tick-borne orthoflaviviruses, (TBFV), tick-borne encephalitis virus (TBEV), Powassan virus (POWV), louping ill virus (LIV) and Langat virus (LGTV), where eigenvector centrality profiles were instead characterised by prominent contributions from PK2 within the xrRNA2 region. Members of the JEV serocomplex similarly grouped together and remained distinguishable from both dengue-associated and tick-borne-associated topologies. These viruses exhibited prominent PK1- and PK5-associated centrality profiles within the xrRNA1 region. Additional orthoflaviviruses, including Iguape virus (IGUV) and Kokobera virus (KOKV), matched most closely to the DENV topology, whereas YFV, Kedougou virus (KEDV), Rocio virus (ROCV) and related viruses occupied separate regions of topology space characterised primarily by PK1-associated architecture. Interestingly, PK5 is the only element with non-zero centrality in both the JEV serocomplex and the TBFVs while being absent from canonical DENV.

**Figure 1:**
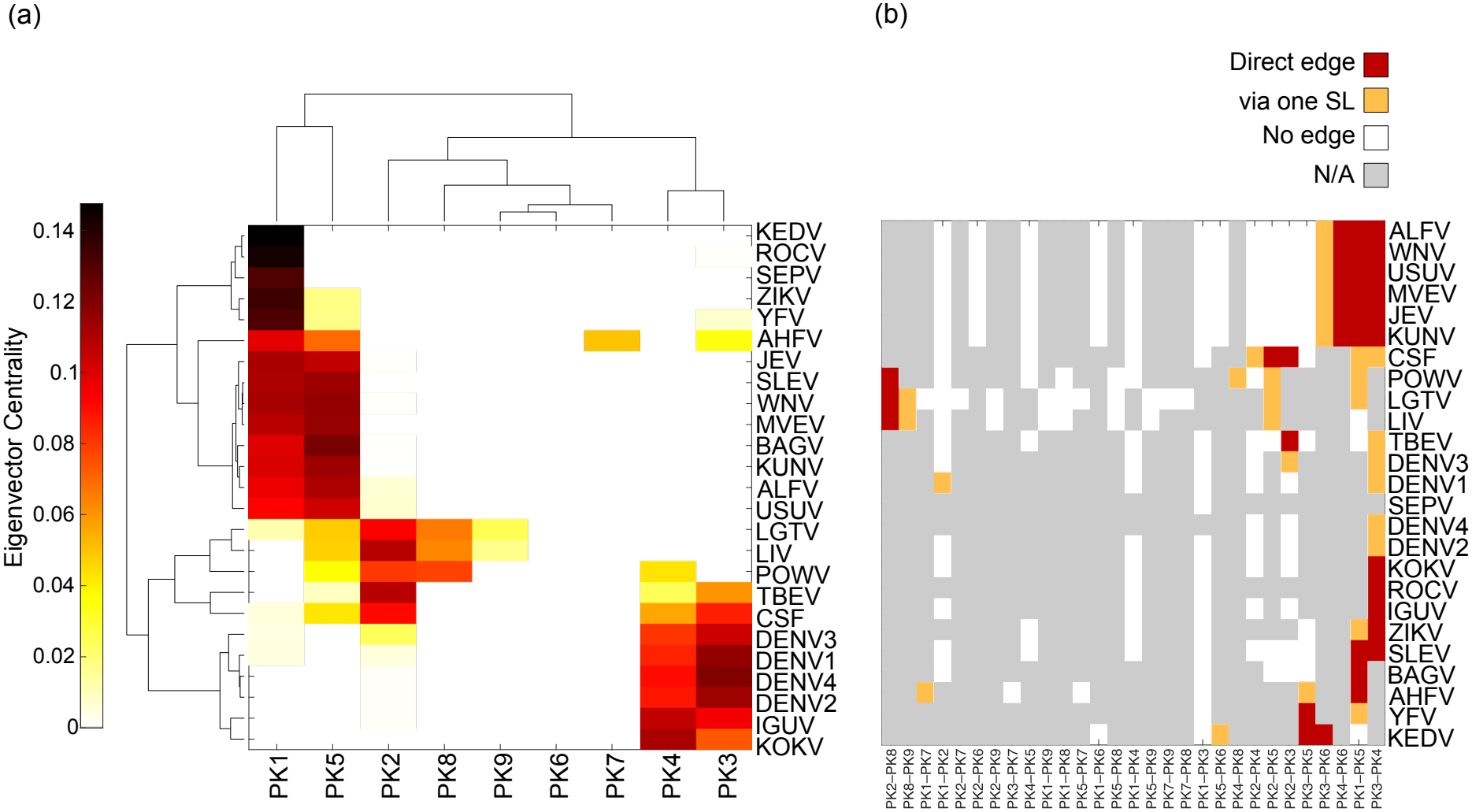
Graph-theoretical analysis identifies lineage-associated topological states across orthoflavivirus 3′-UTRs. (a) Heat map showing eigenvector centrality values (arbitrary units) for structurally homologous pseudoknot elements (PK1-PK9) across 24 representative orthoflaviviruses. Higher values indicate a greater contribution of that element to the global organisation of the corresponding molecule. Rows and columns were ordered by hierarchical clustering for visualisation only, dendrograms indicate ordering and are not interpreted as relationships between viruses. Distinct profiles corresponding to canonical dengue, tick-borne and JEV serocomplex viruses are evident. (b) Pairwise connectivity matrix illustrating direct graph edges between homologous pseudoknot elements. Connectivity patterns are conserved within orthoflavivirus lineages and reveal lineage-specific architectural modules not apparent from centrality analyses alone.

Next, we examined direct graph connectivity between these homologous pseudoknot elements across the orthoflavivirus dataset (**Figure 1**b). Pairwise pseudoknot connectivity patterns were highly conserved within individual lineages and revealed recurrent connectivity architectures not apparent from centrality analyses alone. For example, members of the JEV serocomplex retained direct connectivity in their topologically prominent PK1 and PK5 elements while also simultaneously exhibiting direct connectivity between PK3 and PK4 in xrRNA3 and PK4 and PK6 in xrRNA4 regions, which did not exhibit prominent eigenvector centrality values for these viruses (**Figure 1**a), indicating that pseudoknot importance and pseudoknot connectivity capture distinct aspects of 3′-UTR organisation. Similarly, TBFVs displayed distinct PK2-centred architectures and direct interactions between xrRNA2 and xrRNA3 defining pseudoknots, such as PK2-PK3 interactions in TBEV and PK2-PK8 interactions in POWV, LGTV and LIV, in which DB1, and hence equivalent of PK3 element, is absent. In contrast, unlike other PK1-centered architectures in St. Louis encephalitis virus (SLEV), Bagaza virus (BAGV) and Alkhumra haemorrhagic fever virus (AHFV) that also contained direct PK1-PK5 connectivity, ZIKV only exhibited direct connectivity between PK3 and PK4 elements. Canonical dengue viruses were particularly notable in displaying no direct connectivity between conserved pseudoknot elements despite their prominent PK3 and PK4 centred topology profiles.

### A CSF-derived DENV2 isolate contains a non-canonical 3’-UTR topology

To investigate whether the topological states identified across the orthoflavivirus reference dataset were relevant to naturally occurring neurological disease, we analysed paired DENV serotype 2 (DENV2) isolates recovered from serum and cerebrospinal fluid (CSF) of the same patient (CNS36) exhibiting a case of neurological dengue (35). Because canonical dengue viruses consistently occupied a distinct topological state characterised by PK3- and PK4-dominated architecture and lacked PK5-associated topology, we asked whether a neuroinvasive dengue isolate would retain the canonical configuration or exhibit features associated with alternative orthoflavivirus topologies.

Full genome sequencing of the paired isolates (CNS36-serum GenBank accession number: JX649147.1 and CNS36-CSF GenBank accession number: JX649148.1) revealed that they are >99.5% identical (5) with three synonymous substitutions (**Supplementary Information 4**) encoding identical proteins and two adjacent nucleotide (nt) substitutions in the 3′-UTR at positions 10426 and 10427 (**Supplementary Information 4**), corresponding to PK2. The serum isolate harboured the dinucleotide motif CU, consistent with the DENV2 prototype strain New Guinea C, whereas the CSF isolate exhibited a GC motif at the same position (**Supplementary Information 4**). Further, among 20 independently sequenced clones of the CSF-derived isolate, 16 (80%) contained the GC variant whereas only 4 (20%) retained the canonical CU motif. In contrast, 19 of 20 clones (95%) from the serum-derived isolate retained the CU motif, with a single clone containing a CA variant. The two-nucleotide difference was also observed in sequencing analysis of an earlier passage of the isolates as well as through sequencing of viral RNAs extracted independently in a different laboratory. Together, these observations indicate that the GC motif was strongly enriched within the CSF-derived viral population.

Because the only reproducibly enriched difference between the serum- and CSF-derived isolates mapped to the PK2 region of the 3′-UTR, we next investigated its structural consequences. Secondary structure predictions using the RNAfold programme in the ViennaRNA package (36) for the region spanning SL3 and encompassing PK2, indicated that the CSF isolate is modestly stabilised compared to the serum isolate (ΔΔG = −0.90 kcal/mol). Because RNAfold reports only the single minimum free energy structure, we next performed partition function analysis to assess residue-level base-pairing probabilities across all thermodynamically accessible conformations for the two isolates. Using this approach, we detected an increased base-pairing probability in the region 10424–10428 (+0.28), which contained the CNS36-CSF mutations, but a marked reduction (-0.55) in base-pairing probability for nucleotides in the region 10401–10406 (**Supplementary Information 5**), which correspond to the upstream residues participating in PK2. To investigate this further, we used RNAPKplex (ViennaRNA) to predict pseudoknots in this region (**Supplementary Information 6**). RNAPKplex predicted a pseudoknot in the CNS36-serum sequence (ΔG −11.10 kcal/mol), whereas the CNS36-CSF sequence was predicted to adopt a nested stem-loop instead (ΔG −14.70 kcal/mol). Taken together, these results indicate that the canonical 10424–10428::10424–10428 PK2 interaction present in the serum isolate is substantially weakened or lost in the CSF isolate, and that residues 10424–10428 instead engage in alternative pairing, yielding a modest stabilisation of the CSF isolate structure in this region.

As RNAPKplex only detects primarily H-type pseudoknots and employs heuristic approximations, we confirmed the disruption of canonical DENV2 PK2 in the CSF isolate using three other independent algorithms, namely pKiss, IPknot++ and ProbKnot (**Supplementary Information 7**). In all these predictions, the CSF isolate was indicated to have a disrupted PK2. Remarkably, among naturally occurring sequence variants identified within the 10424–10428 region, nearly all were predicted to retain a PK2-equivalent pseudoknot by at least three of the four algorithms used (**Supplementary Information 7**), also suggesting that loss of canonical PK2 architecture is an uncommon feature among naturally occurring DENV2 variants.

As all four computational approaches independently predicted disruption of the canonical PK2 pseudoknot, we next sought direct experimental evidence for this structural remodelling by characterising the full-length CSF-derived 3’-UTR using cryogenic OrbiSIMS (cryo-OrbiSIMS) guided structure determination (37). Cryo-OrbiSIMS is a hybrid secondary ion mass spectrometry imaging technology (38, 39) recently benchmarked for structural characterisation of RNAs (37). Comparison of per-residue cryo-OrbiSIMS assignments between the CSF and serum isolates, revealed that, overall, the assignment frequencies are highly correlated with a Pearson correlation coefficient R = 0.81 (Figure 1b). This suggested that although the serum and CSF isolate sequences are >99.5% identical, the structures they adopt are sufficiently different. To quantify these differences, the per-residue assignment frequencies were normalised and converted to segment-averaged z-score deviations (Δz) between the two isolates (see Methods). We observed that the Δz values were not uniformly distributed along the 3’-UTR length (**Figure 1**c) but clustered in specific regions. In particular, residues in the SL3 apical loop and those participating in PK2 formation showed significant enrichment for high Δz values (hypergeometric p = 0.00971) (**Figure 2**a,c), indicating significant loss of native interactions in this region. Concurrently, residue 10427 (site of C→G mutation in CSF-isolate), upper stem in DB1 and DB2, and base of PK4 also exhibited structural destabilisation (Figure 2a,c). On the contrary, base of SL3, DB1, PK3 and sHP showed significant gain of native contacts (**Figure 1a**,c). Together with the high correlation of the assignment frequencies, these results suggest that the global architecture of the 3′-UTR is largely conserved with likely rearrangement of only specific structural elements in the CSF-isolate. These rearrangements are significantly enriched in the SL3/PK3 region and influence longer-range RNA interactions in downstream motifs.

**Figure 2:**
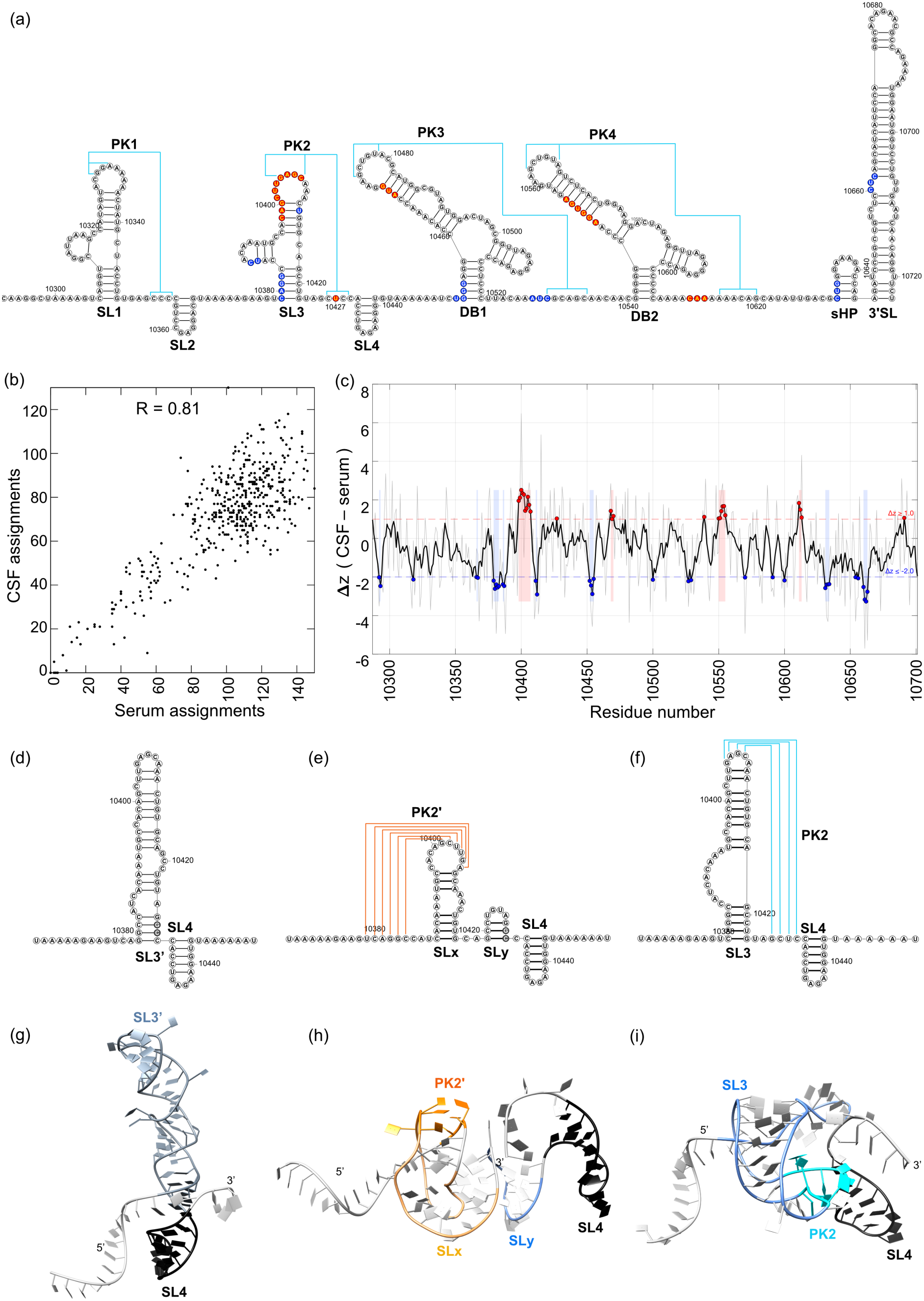
Cryo-OrbiSIMS-restrained modelling resolves two candidate architectures for the CSF-derived DENV2 3′-UTR. Per-residue segment-averaged z-score deviations (Δz, CSF minus serum) mapped onto the secondary structure of the DENV2 3′-UTR. Positive Δz (red) indicates loss of native contacts in the CSF isolate; negative Δz (blue) indicates gain of native contacts. Structural elements are labelled SL1–4, DB1–2, sHP, 3′-SL and PK1–PK4. (b) Correlation of per-residue cryo-OrbiSIMS assignment frequencies between the serum- and CSF-derived 3′-UTRs. Each point is one residue; R is the Pearson correlation coefficient (R = 0.81), indicating that the global architecture is largely preserved despite >99.5% sequence identity. (c) Δz as a function of residue position along the 3′-UTR, segment-averaged over a sliding window of four consecutive nucleotides, indicates localised structural perturbations centred on the SL3/PK2 region. The first and last 5% of the sequence were excluded to avoid edge effects in fragmentation coverage (Methods). (d, e, g, h) Candidate conformations for the PK2 region in CSF-derived 3′-UTR obtained by SHAPEKnots folding under cryo-OrbiSIMS-derived pseudo-energy restraints (ΔG = −75.3 kcal mol⁻¹), 2D folds in (d,e) and corresponding 3D models in (g,h). (f,i) Cryo-OrbiSIMS-restrained model of the serum-derived 3′-UTR (ΔG = −77.1 kcal mol⁻¹), which returns the canonical SL3–PK2–SL4 configuration with 63% structure identity to the conserved model previously proposed for this region. Nucleotides carrying the CSF-specific 10426-GC-10427 substitution are shaded grey; pseudoknot base pairs are drawn as solid lines. PK2 configuration is coloured cyan, whereas remodelled PK2’ configurations is coloured orange.

**Figure 3:**
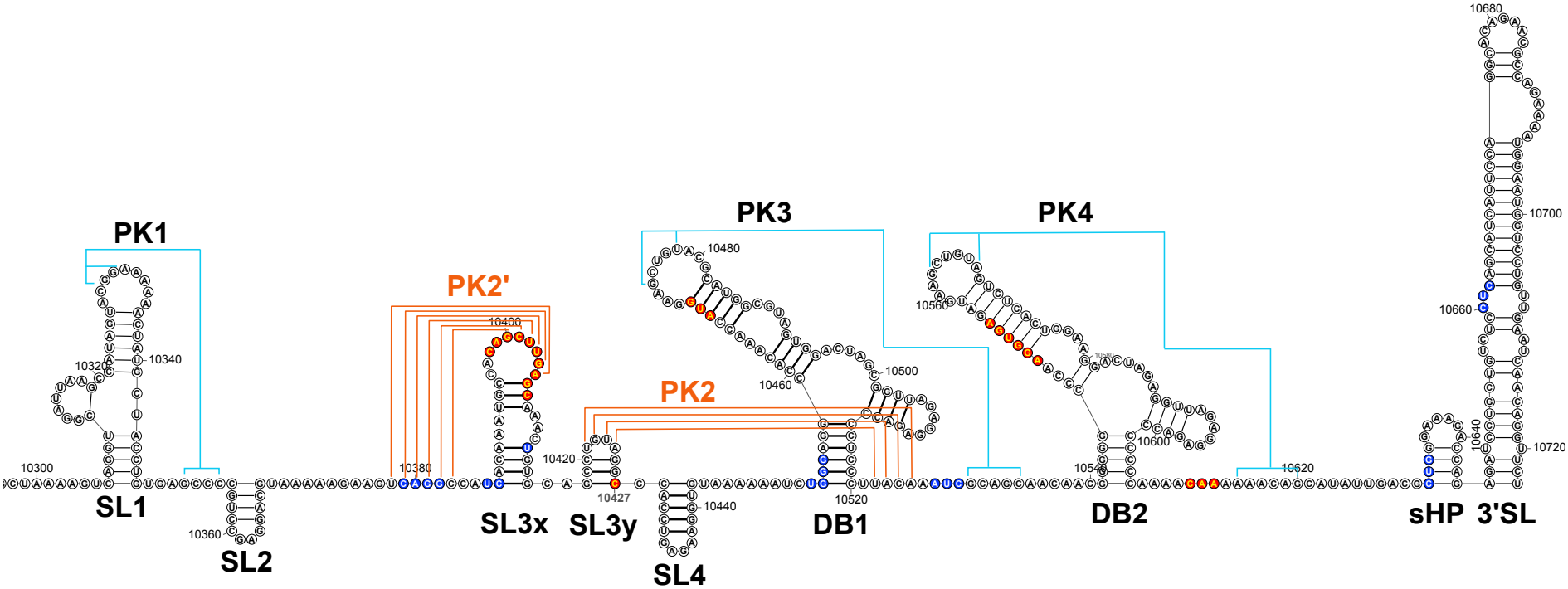
Mapping of the CSF 3’-UTR features onto the full-length 3′-UTR.

To model the structural rearrangements in the SL3/PK3 region, we converted the cryo-OrbiSIMS assignments to pseudo-energy restraints as previously described (37) for *de novo* folding of pseudoknot structures using the SHAPEKnots algorithm (RNAstructure package (40)). This approach led to two possible structures for the CSF-isolate with distinct conformations (**Figure 1**d-e,g-h). In the first (ΔG −75.3 kcal/mol), PK2 is modelled to be completely disrupted and the residues instead participate in a nested stem loop formation (termed SL3’ here) that extends the length of the canonical SL3 and coaxially stacks on SL4 (**Figure 1**-e). In the second conformation (ΔG −70.3 kcal/mol) a pseudoknot interaction (termed PK2’) is modelled between the base stem and apical loop regions of SL3. This splits the canonical SL3 and forms two new stem loops in the region, termed SL3x and SL3y, while the canonical SL4 remains intact (**Figure 1**g-h). By way of comparison, cryo-OrbiSIMS guided modelling of the serum isolate returned the canonical SL3, PK2 and SL4 conformations (ΔG −77.1 kcal/mol) (**Figure 1**f,i) with 63% structure identity to the conserved structure previously proposed for this region.

To obtain independent experimental support for the cryo-OrbiSIMS-derived models, full-length 3′-UTRs were imaged by atomic force microscopy. The CSF 3’-UTR molecule was significantly longer than the serum isolate UTR (48 ± 14 nm versus 40.4 ± 16 nm, mean ± s.d., P = 1.75e-04 (Welch’s t-test); **Supplementary Information 8**), corresponding to nearly 1.2-fold increase in total contour length. We next asked whether this increase discriminated the two candidate conformations. Contour lengths modelled for the SL3′ and PK2′ architectures predicted 1.19-fold and 1.25-fold extensions respectively (**Supplementary Information 8**), both compatible with the measured value. Contour length therefore establishes that the CSF 3′-UTR adopts an extended architecture but does not distinguish between the two models.

Because PK2′ formation splits the canonical SL3 into two stem-loops, SL3x and SL3y (**Figure 2**g-h), we asked whether SL3y contributes a further pseudoknot. Extending the modelling region beyond the canonical xrRNA2 boundary recovered a candidate interaction between SL3y and a region downstream of DB1, accounting for a fifth feature. The five features therefore potentially correspond to PK1, PK2′, the SL3y pseudoknot, PK3 and PK4. This long-range SL3y interaction would additionally account for the cryo-OrbiSIMS perturbation extending into the upper stems of DB1 and DB2 and the base of PK4 (**Figure 2**c), which local rearrangement of SL3 alone does not explain Together, these measurements support extensive reorganisation of the PK2 region and adoption of a non-canonical, PK2′-containing architecture in the CSF isolate.

### The experimentally derived PK2′ architecture converges on a PK5-associated orthoflavivirus topological state

According to the pseudoknot equivalence framework adopted in this study, PK2′ is classed as a PK5 equivalent, whereas the cross-xrRNA interaction mediated by SL3y can be classed as PK2, but strictly has no counterpart among the reference orthoflaviviruses. We therefore asked how the experimentally derived CSF architecture compared with the canonical dengue configuration defined above.

The serum-derived structure, analysed through the identical pipeline, returned centrality and connectivity profiles indistinguishable from the reference DENV1-4 structures, consistent with retention of the conserved SL3-PK2-SL4 architecture (data not shown). However, incorporation of the experimentally determined CSF architecture redistributed topological importance across the molecule (**Figure 1**a). The dominant change was a shift in PK2 centrality from 0.002 in the serum isolate to 0.097, a value within the range observed across TBFVs (0.088–0.113). PK5, otherwise absent in canonical dengue, emerged as a contributing element (0.054), comparable to the intermediate values of LGTV, LIV and POWV but well below those of the JEV serocomplex (0.108–0.125). PK3 and PK4 were retained at substantial, though reduced, levels (0.093 and 0.066), preserving the organisational signature characteristic of dengue viruses. The CSF architecture therefore combines features of both configurations and corresponds to none of the 23 reference structures.

Connectivity analysis identified the rearrangement underlying this redistribution. In all four canonical dengue serotypes, PK2 is structurally present but makes no direct connection to PK1, PK3 or PK4. In the CSF isolate, PK2 acquires direct connectivity to both PK3 and PK5 and indirect connectivity to PK4 (**Figure 1**b), converting a topologically isolated element into a three-way hub. Direct PK2-PK3 connectivity is otherwise observed only in TBEV, and equivalently PK2-PK8 in POWV, LGTV and LIV. This rewiring is consistent with the long-range SL3y interaction described above. Together, these results indicate that the two-nucleotide substitution displaces the DENV2 3′-UTR from the canonical dengue configuration into an architecture combining dengue- and tick-borne-associated features, and that it does so by converting PK2 from an isolated element into an organisational centre of the molecule.

### Loss of canonical PK2 shifts the XRN1 stall site and yields a new candidate subgenomic RNA from CSF 3’-UTR

We next asked whether the topological transition of the CSF isolate 3′-UTR alters sfRNA production. The rearrangement we modelled falls within the xrRNA1 region and because XRN1 stalling depends on tertiary architecture, a change in pseudoknot register would be expected to shift the position at which XRN1 halts. To test this, we subjected 3′-UTRs from both isolates to *in vitro* digestion with recombinant XRN1. The serum 3′-UTR yielded a single resistant fragment of 423 nt, matching canonical sfRNA1 (**Figure 4a**). The CSF 3′-UTR instead yielded a fragment of 406 nt, which is 17 nt shorter than sfRNA1 and ∼58 nt longer than canonical sfRNA2. We refer to this fragment as sfRNA1Δ here (**Figure 4a**). A stall site displaced ∼17 nt into the sfRNA1 element is the outcome predicted by PK2’ formation (**Figure 2**e) and is less readily accounted for by the alternative SL3′ conformation.

**Figure 4:**
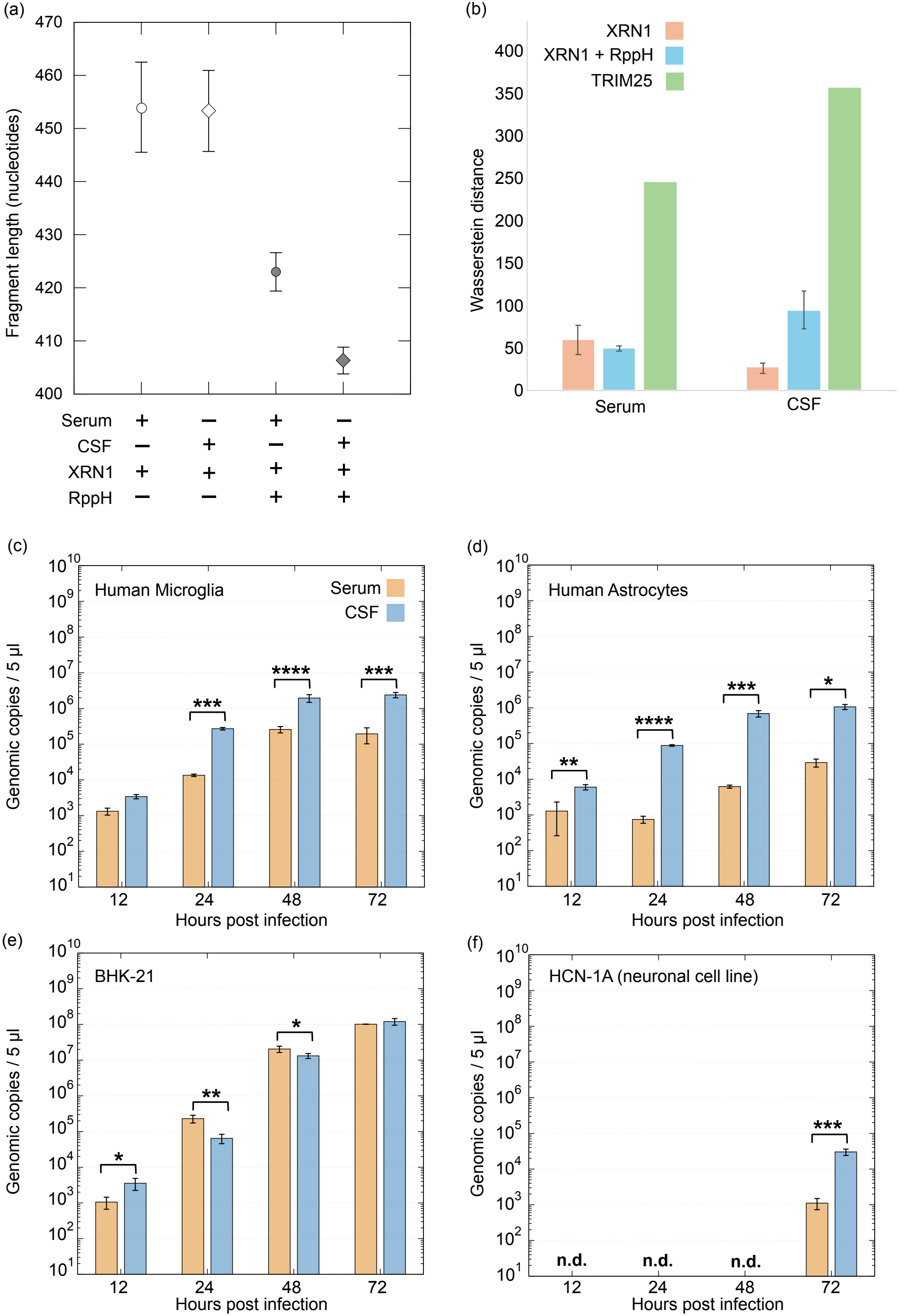
Remodelling of PK2 in CSF 3’-UTR alters XRN1 susceptibility, sfRNA identity and replication in CNS-resident cells. (a) XRN1 digestion products generated from *in vitro* transcribed serum and CSF 3′-UTRs and resolved using TapeStation electrophoresis. The serum isolate produces canonical sfRNA1, whereas the CSF isolate yields a shorter XRN1-resistant fragment (sfRNA1Δ) consistent with a shifted exoribonuclease stall site. (b) Structural perturbation of serum and CSF 3′-UTRs measured by cryo-OrbiSIMS following incubation with recombinant XRN1, activated XRN1 (RppH + XRN1), or full-length TRIM25. Structural differences are expressed as Wasserstein distances between protein-bound and apo RNA spectra. A larger distance corresponds to a greater structural difference between the apo and protein-containing samples. Data are mean ± s.d. of three technical replicates except the TRIM25 condition, which was performed in duplicate (n = 2). (c–f) Replication of the CNS36-serum and CNS36-CSF isolates in (c) primary human microglia, (d) primary human astrocytes, (e) BHK-21 cells and (f) the human neuronal cell line HCN-1A. Data are shown as mean ± SD from three independent biological replicates. Statistical analyses are described in Methods. n.d. denotes where quantification was not performed at the corresponding timepoints.

To further explore the functional relevance of these structural changes, we performed cryo-OrbiSIMS analysis of the 3′-UTRs in the presence of recombinant XRN1, XRN1 + RppH and full-length TRIM25. Here, we compared the distance between the two spectra using Wasserstein metric as previously described (37) with a higher metric corresponding to higher structural difference between the 3’-UTRs in apo v/s protein containing samples. XRN1 presence alone produced no substantial change in the cryo-OrbiSIMS spectra of either serum or CSF 3’-UTR (Wasserstein distances between 20–50 units). Upon addition of RppH, the XRN1 exoribonuclease activity is activated and we see a 3.6 fold increase the Wasserstein distance between apo and digested CSF 3’-UTR spectra (from 26.09 ± 5.4 to 94.59 ± 21.9), while the serum 3’-UTR distance decreases marginally (49.54 ± 2.85 units). Incubation with full-length TRIM25 produced the largest spectral change of any condition tested in both isolates (serum 245.1 ± 64.7; CSF 356.6 ± 35.5 Wasserstein units. These findings support the hypothesis that the CNS36-CSF mutations not only affect RNA stability and sfRNA processing but may also modulate interactions with host antiviral proteins.

### The CSF isolate replicates more efficiently in CNS-resident cell types

To investigate whether the structural changes in the CSF 3′-UTR, the emergence of the novel sfRNA1Δ fragment and apparent enhanced engagement with TRIM25 confer an advantage to the CSF isolate, we compared the replication kinetics of CNS36-serum and CNS36-CSF isolates in human neuronal cell types. These assays were designed to functionally validate the hypothesis that altered sfRNA biogenesis influences viral fitness in CNS-relevant environments.

In BHK-21 cells, both isolates exhibited similar replication profiles, with no significant difference in viral titres at 72 hours post-infection (hpi), as measured by plaque assay and quantitative RT-PCR (**Figure 4e**). This suggests that the structural differences in the 3′-UTR do not affect replication in non-neural mammalian cells. However, in primary human astrocytes and microglia (key immune and support cells in the CNS) the CNS36-CSF isolate consistently achieved significantly higher viral RNA levels than the serum-derived isolate at 72 hpi (P < 0.001; **Figure 4c,d**). This enhanced replication was also observed in the human neuronal cell line HCN-1A, where only a single time point was assessed due to slow replication kinetics and limited cell availability (**Figure 4f**). Again, the CNS36-CSF isolate showed significantly higher copy numbers (P < 0.001). No replication of either isolate was detected in primary human meningeal cells (**Supplementary Information 9**), despite successful replication of JEV strain VNCNS678 under identical conditions, confirming cell viability and permissiveness to orthoflavivirus infection (**Supplementary Information 9**). These findings suggest that the CNS36-CSF isolate is better adapted to replicate in CNS-resident cells, potentially due to its altered sfRNA profile and/or modified host interactions.

## DISCUSSIONS

Here we show that orthoflavivirus 3′-UTRs occupy a small number of discrete topological states independent of nucleotide sequence, and that a naturally occurring dengue virus isolate recovered from the cerebrospinal fluid of a patient with neurological disease has transitioned between states as a consequence of a two-nucleotide change in the 3’-UTR. Previous analyses of orthoflavivirus 3′-UTRs have largely treated the region as a collection of discrete functional modules, with virulence determinants mapped to individual stem-loops, xrRNA elements or protein-binding motifs. The present results indicate that the relationships between these modules are organised, lineage-associated, and capable of being remodelled by minimal sequence variation.

A notable feature of the graph framework is that it separates two distinct properties of RNA architecture. Eigenvector centrality identifies the pseudoknots that dominate the overall organisation of the molecule, whereas pseudoknot connectivity describes how these elements are assembled into recurring architectural modules. That these measures are not redundant is illustrated by members of the JEV serocomplex, in which the xrRNA3 and xrRNA4 pseudoknots exhibit direct connectivity without prominent centrality, and by canonical dengue viruses, which display prominent PK3- and PK4-centred topology in the absence of any direct connectivity between these pseudoknots. The recovery of recognised orthoflavivirus groupings from topology alone, together with its preservation under unit and randomised edge weights, suggests that these relationships are driven by architectural organisation rather than by parameterisation.

Interestingly, PK5 emerged as the most consistently represented architectural feature outside the canonical dengue topology. Prominent PK5-associated topology was observed across multiple lineages, including members of the JEV serocomplex and several tick-borne orthoflaviviruses, while being absent from the canonical dengue-associated topology. This observation suggested that PK5 may define a higher-order architectural feature shared across otherwise divergent orthoflavivirus lineages. PK5 also repeatedly appeared within topologies of neurotropic orthoflaviviruses while remaining absent from the canonical dengue architecture. This observation suggests that structural signatures associated with neurological disease may be detectable within orthoflavivirus RNA architecture independently of phylogenetic relationships.

The CNS36-CSF isolate differed from the paired serum isolate by only two adjacent nucleotides within the 3′-UTR, encoded identical viral proteins, and nonetheless adopted an architecture that no longer occupied the canonical dengue state. Further, among naturally occurring sequence variants within the 10424-10428 region, almost all were predicted to retain a PK2-equivalent pseudoknot by at least three of four algorithms; the single exception, the AGCAC variant (GenBank accession AF204178), has previously been reported to display strong neurovirulence following intracranial inoculation in mice (41). That the only other variant predicted to disrupt PK2 was independently identified as neurovirulent is striking, although with only two instances, the observation remains suggestive rather than conclusive.

It is also important to be precise about which capability is implicated. The AF204178 phenotype was established by intracranial inoculation, which bypasses neuroinvasion entirely, and the CNS36-CSF isolate was recovered from a compartment that the virus had already entered (35). Thus, neither observation speaks to neuroinvasive capacity.

The enhanced replication of the CSF isolate in astrocytes, microglia and neuronal cells likewise supports neurotropism and neurovirulence rather than CNS entry. We therefore interpret loss of canonical PK2 architecture as a candidate determinant of neurovirulence, and explicitly not of neuroinvasion. This distinction also qualifies the cross-orthoflavivirus comparison, since the lineages in which PK5-associated topology recurs, principally the TBFVs and the JEV serocomplex, are both neuroinvasive and neurovirulent, and the available reference set cannot separate the two capabilities. Attenuated vaccine strains, in which neuroinvasiveness and neurovirulence are experimentally uncoupled and in which 3′-UTR determinants are already known to contribute to attenuation, represent the natural system in which this ambiguity could be resolved. Further, we cannot interpret PK5 as a neurovirulence determinant in itself nor neurological disease as being governed by any single structural element. Rather, PK5 appears to form part of a broader architectural state that recurs across otherwise divergent lineages, and whether this reflects convergent evolution, shared folding constraint or adaptation to comparable host environments remains unresolved.

Functionally, loss of canonical PK2 architecture was associated with altered XRN1 susceptibility, production of a novel 406-nucleotide fragment, and enhanced replication in CNS-resident cell types. The 406-nucleotide species is shorter than canonical sfRNA1 and approximately 58 nucleotides longer than canonical sfRNA2 and therefore does not correspond to any previously described DENV2 sfRNA. This fragment implies the formation of a XRN1-resistant structure in a shifted register, consistent with the PK2′ architecture and inconsistent with the alternative SL3′ conformation. This is of particular interest because the canonical sfRNA repertoire of DENV2 has been associated with host adaptation, with sfRNA1 and sfRNA2 enriched in human-adapted viruses and sfRNA1, sfRNA3 and sfRNA4 in mosquito-adapted viruses (15, 34). sfRNA1d corresponds to neither configuration, suggesting that adaptation to a host compartment may constitute a third axis of xrRNA tuning, alongside the human- and mosquito-adapted states already described. We however note that *in vitro* digestion of a naked transcript reports on the solution structure of the 3’-UTRs analysed here rather than on sfRNA biogenesis in infected cells.

The cellular specificity of the replication phenotype constrains the likely mechanism. No difference in replication was observed between the isolates in BHK-21 cells, whereas the CSF isolate achieved significantly higher viral RNA levels in primary human astrocytes, microglia and the HCN-1A neuronal line. This argues against a generalised replication advantage and in favour of an interaction with cellular machinery that differs between these environments. Two classes of mechanism are consistent with the data. The first concerns the established activities of sfRNAs as competitive ligands for host RNA-binding proteins, including sequestration of G3BP1, G3BP2 and CAPRIN1 and interference with TRIM25-dependent RIG-I signalling (12–14); because neurons, astrocytes and microglia differ markedly in interferon competence and in stress-granule composition, an altered sfRNA species would be expected to produce cell-type-dependent effects of this kind. This model predicts that the replication advantage of the CSF isolate should be attenuated in cells lacking G3BP1 or competent interferon signalling, which we observe in interferon incompetent BHK-21 cells. Further, if sfRNA–TRIM25 binding is the immune-suppression axis utilised by DENV2, then a CSF-specific conformer that engages TRIM25 more extensively is a mechanistic link from structure straight to pathogenesis. However, the TRIM25 condition was performed in duplicate (n = 2), so these values are reported descriptively, and no statistical comparison is drawn between isolates or against the XRN1 conditions. A third possibility is that remodelling of SL3 into the SL3x and SL3y elements generates novel protein-binding surfaces. This would be directly analogous to the bipartite Musashi-1 site within the ZIKV 3′UTR, which confers neurotropism through recognition by a host protein enriched in neural cells (16), and would imply convergence on a comparable mechanism from an unrelated lineage. These possibilities are not mutually exclusive and are experimentally separable.

Several limitations should be acknowledged, of which the most consequential concern causality. Definitive attribution of the phenotype to the 3′UTR substitution will require reverse genetics in an infectious clone background. The isolates differ by three synonymous substitutions in addition to the two 3′-UTR nucleotides. Synonymous substitutions are not necessarily phenotypically silent, since they may alter local RNA structure, codon usage demand or long-range interactions, and we cannot formally exclude a contribution from these changes to the replication phenotype observed in neural cells. Relatedly, the isolates were amplified in live *Toxorhynchites splendens* before three passages in C6/36 cells, and 3′-UTR architecture is known to respond to host switching (15, 34); although the dinucleotide difference was present at an earlier passage and in independently extracted RNA, selection during primary amplification cannot be wholly excluded. Third, no cell-derived sfRNA species were characterised here, and the inference that altered XRN1 susceptibility translates into an altered sfRNA profile during infection requires direct confirmation in infected neural cells. Lastly, the study describes a single clinical case and cannot establish the prevalence of PK2 remodelling among neurological dengue infections, although this is supported in principle by AF204178 phenotype and by findings reported by Tun and coworkers on neurotropic DENV2 (5).

Computational prediction identified disruption of canonical PK2 in the CSF isolate reproducibly and across independent algorithms, but the PK2′ conformation emerged only from cryo-OrbiSIMS-restrained modelling, with discrimination between candidate conformations requiring AFM and XRN1 digestion. Prediction was therefore informative about the loss of an architectural element but not about its replacement, which is the feature that defines the topological transition. Since the present framework is built upon pseudoknots, the class of interaction that structure prediction recovers least reliably, we do not claim that neurovirulence-associated architectures can be assigned from sequence alone. A more defensible formulation is a two-tier approach in which sequence-based screening identifies candidate architecture-disrupting variants for experimental structural resolution. The identification of AF204178 by prediction alone, subsequently corroborated by an independently reported neurovirulent phenotype, provides preliminary support for the triage step.

Notwithstanding these limitations, the convergence of comparative topological analysis, restrained structural modelling, single-molecule imaging, in vitro biochemistry and virological phenotyping supports a model in which orthoflavivirus 3′-UTRs occupy discrete architectural states that are susceptible to remodelling by minimal sequence change, and in which such remodelling has measurable consequences for exoribonuclease resistance and for replication in cells of the central nervous system. More broadly, the results demonstrate that graph-theoretical representations of RNA structure can expose organisational principles that are not accessible through sequence comparison or conventional secondary-structure analysis, and provide a framework within which the evolution and functional consequences of viral RNA architecture can be examined across otherwise divergent lineages.

## METHODS

### Graph representations of orthoflavivirus 3’-UTR structures

2D structures of 3’-UTRs for 23 representative orthoflaviviruses spanning phylogenetically distinct lineages including mosquito-borne and tick-borne lineages were obtained from experimentally supported structural models described previously (34). The structures were converted into bpRNA-align format (42) which annotates every nucleotide according to its structural context (**Supplementary information 10**). Unlike conventional connectivity table (CT) or dot-bracket formats that primarily record base-pairing relationships, bpRNA-align explicitly represents RNA architecture as interconnected structural elements and uses the annotations to align structures element by element, enabling direct comparison between homologous structural features across divergent orthoflaviviruses. Pseudoknot annotations were manually curated to establish a unified nomenclature across orthoflavivirus lineages. Rather than numbering pseudoknots according to their order of occurrence within individual genomes, pseudoknots were assigned according to structural homology. PK1-PK9 therefore represent equivalent architectural elements across orthoflaviviruses (**Supplementary information 1**).

Each “segment”, defined as a contiguous stem-containing structural unit in the bpRNA-align representation, and “pseudoknot” element in the 3’-UTR structure was represented as a graph node. Graph nodes therefore correspond to higher-order structural modules rather than individual nucleotides, base pairs, or secondary-structure elements. Structural features such as bulges and loops connecting the segments and pseudoknots were coded as graph edges.

To distinguish different classes of structural connectors, each edge was weighted according to the connector type (c) and connector length (L), *w_c_* = *f_c_*(*L*). Hairpin connectors were assigned maximal weights at intermediate loop lengths using a Gaussian weighting function, whereas bulges, internal loops, multiloops and external loops were weighted using length-dependent decay functions (**Supplementary information 11**). These weighting schemes were intended to provide a biologically informed representation of architectural connectivity, structural flexibility and long-range interactions mediated by the connectors rather than a thermodynamic model of RNA folding. To assess whether conclusions depended on weighting assumptions, analyses were repeated using unit edge weights and random edge weights. Major clustering patterns were preserved across all weighting schemes (**Supplementary information 12**) with random weights are only perturbing the strength of edges, demonstrating that observed relationships were driven primarily by graph topology (who is connected to whom) rather than edge-weight parameterisation (exact value assigned to the connection). Lastly, to preserve the local structural context around pseudoknots, supplementary edges were introduced between pseudoknots and neighbouring domains using a neighbourhood threshold of 21 nucleotides, which corresponded to the modal separation between neighbouring pseudoknots observed across the orthoflavivirus dataset.

An adjacency matrix was generated from the weighted graph representation using Graph and Network Algorithms toolbox in MATLAB 2024a, and comparative analysis performed using eigenvector centrality metric to quantify the influence of a structural element (node) in the global 3’-UTR architecture. Equivalent nodes were matched across viruses using the manually curated pseudoknot homology framework (PK1-PK9), enabling direct comparison of structurally corresponding architectural features despite variation in nucleotide sequence and overall UTR length.

### Cryogenic OrbiSIMS sample preparation, data collection and data analysis

Cryogenic OrbiSIMS was performed as previously described (37). Briefly, 3 μl of 100 nM UTR RNA was spotted onto a 50 nM layer of gold adhered to a 3D printed sample holder and allowed to absorb as a monolayer for 45s before blotting excess sample away. The sample holder was then plunge frozen in liquid nitrogen using a VCT/VCM system and the samples transferred to the OrbiSIMS instrument under frozen-hydrated conditions.

All OrbiSIMS data were collected under cryogenic conditions at −150 °C. For each sample, data was collected in three replicates in the negative polarity. Data from empty sample wells and those containing the OrbiSIMS optimised buffer were used as reference for filtering true positive peaks from the sample spectrum. Due to the adsorption of the samples as a thin layer, each measurement took a couple of minutes to complete before the whole sample got sputtered away by the incident argon beam. Mass calibration of the Q Exactive instrument was performed once a day using silver cluster ions. Electron flood gun and argon gas flooding were used for charge compensation, and the target potential was set to −57 V in negative polarity and +57 V in positive polarity. Single beam 20 keV Ar3000+ with Orbitrap Q Exactive analyser were used for all measurements and the current of the primary beam was 230 pA, total ion dose was 3.65 × 1013 ion/cm2 and probed surface area was 200×200 µm. For all Orbitrap data, mass spectral information was collected in the range *m/z* = 150 − 2250. The mass resolving power of the Orbitrap analyser was set to 240,000 at *m/z* = 200.

IonToF SurfaceLab 7 was utilised to extract peak lists from the raw spectra and all subsequent analysis was performed using MATLAB 2024a and BASH shell scripting. The OrbiSIMS mass spectrum was first pre-processed to retain overlapping *m/z* values between the three technical replicates and remove those overlapping with the reference spectrum. These pre-processed peaks were assigned to DENV2 RNA fragments using an in-house algorithm (43). Here, the frequency of assignment, i.e. the number of times a residue is assigned in the cryo-OrbiSIMS spectrum, is directly proportion to its number of native contacts in the parent RNA conformation as previously benchmarked (37). The assignment counts for each residue were thus used as indicators of structural similarities between CNS36-serum and CNS36-CSF 3’-UTRs.

For each RNA, “expected” fragment counts (q) were computed from theoretical probabilities, which accounted for the fragment length, charge states, adducts, and detection polarity, and compared with the experimentally observed counts (µ) to calculate per-residue log_2_ fold changes (log₂(q/μ)) and z-scores ((q−μ)/√μ). Residues in the first and last 5% of each sequence were excluded to avoid edge effects, where fragmentation coverage is often spurious. Z-score is thus a standardised measure to indicate how much a residue’s observed assignment count deviates from the expected or mean frequency across the full-length RNA, and the difference between isolates (Δz) highlights statistically meaningful shifts in the cryo-OrbiSIMS assignments for the two samples. However, raw per-residue z-scores can fluctuate due to random noise or local experimental variation. To reduce this noise and capture short-range trends, z-scores were segment-averaged over a sliding window of 4 consecutive nucleotides to reveal localised regions of structural destabilisation (positive Δz, increased accessibility) and protection (negative Δz, reduced accessibility). Mutation-adjacent windows (±5 residues) were also tested for enrichment of highly perturbed residues using a hypergeometric test, which estimates the probability of observing as many or more top-ranked residues in a window by chance.

### Virus isolation and propagation

The samples analysed in this work were obtained from an earlier clinical study of neurological dengue in Vietnam (35). DENV2 isolates were obtained from both the serum and cerebrospinal fluid samples of an 18-year-old male referred to Ho Chi Minh City Hospital with a 2-day history of fever, headache, vomiting, neck stiffness and petechial rash. The patient (patient 3 in (35)) had meningism but no CSF pleocytosis and recovered after 7 days. The isolates were originally obtained by injecting undiluted samples into live *Toxorrhyncites splendens* mosquitoes and using extracts from positive-testing mosquitoes to inoculate C6/36 cells to yield seed virus (35). The working stocks of the isolates used in this study were passaged a total of three times in C6/36 cultures.

### Viral RNA extraction and genome sequencing

Viral RNA was extracted from cell culture media using a QIAamp Viral RNA Mini Kit (QIAGEN Cat. No. 51902) according to the manufacturer’s guidelines. For reverse transcription, 4 µl of RNA was combined with 10 pmol of antisense primer, incubated at 70°C for 5 minutes and then quick chilled on ice for 5 min. The 5 µl RNA/primer mix was added to 15 µl reverse transcription buffer (4 μl ImProm-II 5X reaction buffer (Promega), 3 mM MgCl_2_ (Promega), 500 μM each dNTP (Eppendorf), 0.5 μl Recombinant RNasin Ribonuclease Inhibitor (Promega), 1 μl ImProm-II reverse transcriptase (Promega)), and incubated at 25°C for 5 min, 42°C for 60 min and 70°C for 15 min. Tiled amplicons were obtained by PCR with cycling conditions dependent on the primer pairs used (**Supplementary Information 13**). The PCR products were resolved by agarose gel electrophoresis, excised from the gel and purified using a QIAquick gel extraction kit (QIAGEN) according to the manufacturer’s protocol. In addition to direct sequencing, PCR products were ligated into pGEM^®^-T Easy vector (Promega) according to the manufacturer’s protocol. The PCR products were sequenced with both the sense and anti-sense primers and at least 3 plasmids containing the PCR product were sequenced in both directions using the universal M13 forward and reverse primers (Lark Technologies Ltd, Essex, UK, using an Applied Biosystems 3730*xl* DNA Analyzer). Sequence data were compiled, edited and analysed using the VectorNTI software (Invitrogen) to obtain consensus sequences. To investigate the quasispecies nature of the isolates, a 427-nucleotide region of the 3’UTR was amplified and 20 randomly selected plasmids were sequenced for each isolate. The mean diversity for each isolate was calculated as the number of substitutions divided by the total number of nucleotides sequenced.

### Replication Kinetics

BHK-21 cells were maintained in RPMI 1640 containing 2 mM L-glutamine and 25 mM HEPES with 4% heat-inactivated FBS; HCN-1A human cortical neuronal cells (ATCC CRL-10442) in modified DMEM with 10% fetal bovine serum (FBS); and primary human astrocytes (ScienCell 1800), meningeal cells (ScienCell 1400) and microglia (ScienCell 1900) in the matched ScienCell basal media with 1% of the corresponding growth supplement and 2% FBS (astrocytes, meningeal cells) or 5% FBS (microglia). All media contained 100 U/ml penicillin G and 100 µg/ml streptomycin sulphate, and all vessels used for primary CNS cells and HCN-1A cells were coated with poly-L-lysine at 2 µg/cm (ScienCell). Because both CNS36 isolates are quasispecies populations, each was plaque-purified three times in C6/36 cells before use, and homogeneity was confirmed by sequencing ten 3′-UTR clones per isolate, all of which carried the expected dinucleotide (CU for serum, GC for CSF). Working stocks were prepared in C6/36 cells and titrated by plaque assay on BHK-21 cells under a 1% low-melting-temperature agarose overlay, with fixation in 10% formal saline and staining in 0.1% naphthalene black. The prototype DENV2 strain New Guinea C and the JEV strain VNCNS678 were included as controls.

Cells were seeded into 12-well plates at 2 x 10⁵ per well and infected the following morning at a multiplicity of infection of 0.1 pfu/cell in 1 ml serum-free medium, in triplicate for each virus at each time point alongside virus-free controls. After 1 h the inoculum was removed, monolayers were washed twice in PBS, and 2 ml maintenance medium containing 2% FBS was added (0 h). Supernatant was harvested at 4, 8, 12, 24, 48 and 72 h post-infection, each time point from a separate well, clarified by centrifugation and stored at −70°C. HCN-1A cells were assessed at 72 h only, because they grew more slowly and to a lower confluence than the other lines and the cell numbers required for all time points could not be generated.

Viral RNA was extracted from 140 µl clarified supernatant (QIAamp Viral RNA Mini Kit, QIAGEN), reverse-transcribed with ImProm-II reverse transcriptase (Promega) primed with the relevant antisense primer and quantified by TaqMan PCR using DENV2- or JEV-specific primer and probe sets (**Supplementary information 13**) on a DNA Engine Opticon 2 real-time detection system (MJ Research/Bio-Rad). Copy numbers were interpolated from a plasmid standard curve run on every plate (amplification efficiency 93.1%, R² = 1.00); each sample was assayed in triplicate and titres are expressed as genome copies per 5 µl. Reactions from virus-free controls returned no C_t_ value or a C_t_ above 40 and were scored as negative. Infectious titre in BHK-21 supernatants was determined by plaque assay; because RT-qPCR and plaque assay returned closely similar kinetic profiles for the BHK-21 time-course, subsequent time courses were quantified by RT-qPCR alone.

Each reported titre is the mean of three infected wells assayed in triplicate, with 95% confidence intervals. Cell types were not compared with one another, because they differ in medium composition and serum concentration.

### *In vitro* transcription

DENV2 3′-UTR sequence (10273-10724) of the prototype New Guinea strain C was used (GenBank AF038403.1) to create a template for *in vitro* transcription (IVT) of the full length 3′-UTR RNA using T7 RNA polymerase. Briefly, the template was commercially synthesised by GenScript and cloned into pGEX-4T-1 backbone using *BamH*I and *EcoR*I restriction enzymes. A T7 promoter site and a seven-nucleotide linker were introduced upstream of the 3′-UTR sequence. The linker has been previously shown to increase the *in vitro* yield from IVT kits. For CNS36-CSF, the identical construct was used except 155-CT-156 was changed to 155-GC-156 in the commercially synthesised template. The Promega T7 RiboMAX™ Express Large Scale RNA Production System (P1320, Promega Corp., WI, USA) was used to perform T7 RNA polymerase based IVT from the template linearised with *EcoR*I. The linearised template was concentrated to approximately 140 ng/µl using 10K Vivaspin® 500 (VSO101) ultrafiltration centrifugal concentrator to obtain optimal yield from the IVT reaction. The final IVT product was purified using Monarch® RNA Cleanup Kit (T2040L) (50 μg) (NEB, MA, USA). The IVT yield was optimised through a time series, and the quality of the purified product was analysed by the 4200 TapeStation system (Agilent Technologies Inc, CA, USA) at the DeepSeq Facility (University of Nottingham, Nottingham, UK). A 100 nM concentration of the UTR RNA was used for cryogenic OrbiSIMS in OrbiSIMS-optimised buffer (1x PBS supplemented with 7.5% glycerol and 5 mm MgCl_2_).

### Secondary Structure Prediction

Secondary structure predictions were performed using the ViennaRNA package v2.6.4. For both the serum and CSF isolate, a 52-nt segment spanning SL3 and containing the pk2 region of the 3′ UTR was used for the predictions. Minimum free energy (MFE) structures were predicted using RNAfold with default parameters, and the corresponding Gibbs free energies of formation (ΔG) were recorded. To capture the full ensemble of accessible structures with residue-wise base-pairing probabilities, RNAplfold was use with sliding window parameters to cover the full length of the segments analysed. These outputs were used to quantify and compare pairing propensities at nucleotides 10401–10406 and 10424–10428 between both the isolates. Pseudoknot predictions were made for all sequence variants of the 3’ UTR region using four independent algorithms (**Supplementary Information 7**) making convergence across algorithms a strong indicator of robust pseudoknot prediction.

### AFM Imaging and data analysis

All AFM measurements were performed in liquid following a published protocol. Imaging was carried out in PeakForce Tapping mode on a Dimension XR FastScan (Bruker), using FastScan D cantilevers (Bruker). The PeakForce Tapping amplitude was set to 10 nm, and the PeakForce Tapping frequency to 8 KHz on the Dimension XR. The PeakForce setpoint was maintained in the range 10-20 mV, corresponding to peak forces of <70 pN. The number of samples per line was selected to maintain a resolution of at least 1 px/nm. All AFM images were processed using TopoStats, a Python pipeline for the automated processing and analysis of AFM data (https://github.com/AFM-SPM/TopoStats). Processing was carried out using the following steps: an initial flatten removes image tilt by subtracting a plane, then, to remove line-to-line variation from the raster scan process, the median of each row is subtracted. Finally, to remove bowing effects, a horizontal quadratic polynomial is subtracted. Finally, a gaussian blur of sigma = 0.5 pixels was applied to reduce high frequency noise in the image.

## ACKNOWLEDGEMENT

The authors would like to thank the Anne McLaren Fellowship, University of Nottingham and Leverhulme Trust grant to ANB; University of Nottingham School of Veterinary Medicine and Science, University of Nottingham, for funding to AC; MRC AIM Doctoral Training Funding to LS, and Joint University of Nottingham and Adelaide University funding to JOH; the Engineering and Physical Sciences Research Council (EPSRC) grant code EP/P029868/1, which funded the OrbiSIMS instrument at the University of Nottingham and the support of the Henry Royce Institute for advanced materials funded through EPSRC EP/R00661X/1. The authors would like to thank Dr Anna Kotowska, Research Fellow and SIMS Facility Manager, nmRC, University of Nottingham, for performing the cryo-OrbiSIMS data collection required for this work, and the DeepSeq Facility, University of Nottingham, for analysis of in vitro transcribed RNA quality. The authors would like to thank Dr Toshana Foster for gifting TRIM25 used in this study (MRC New Investigator Grant MR/W002167/1 to Dr Foster) and Professor Alan Barrett for initial advice on the project. The authors thank all those involved in the 1995 study of aetiology in suspected central nervous system infection in Ho Chi Minh City, Vietnam, during which the CNS36 isolates were obtained, and acknowledge the patients who took part in that study.

## DATA AND CODE AVAILABILITY

The complete genome sequences of the paired DENV2 isolates analysed in this study are available in GenBank under accessions JX649147.1 (CNS36-serum) and JX649148.1 (CNS36-CSF). The 3′-UTR secondary structure models for the representative orthoflaviviruses were taken from previously published experimentally supported models (34). GenBank accessions for the naturally occurring 3′-UTR sequence variants analysed in Supplementary Information 7 are listed in the corresponding table. Cryo-OrbiSIMS mass spectra, peak lists and per-residue assignment counts for the serum- and CSF-derived 3′-UTRs, in apo form and in the presence of XRN1, XRN1 with RppH and TRIM25, can be made available upon request from the corresponding author. Similarly, the cryo-OrbiSIMS-restrained structural models of the serum- and CSF-derived 3′-UTRs, the bpRNA-align annotations, the curated pseudoknot homology assignments (PK1–PK9), the graph adjacency matrices and the computed eigenvector centrality and connectivity values can be made available upon request from the corresponding author. All source data underlying the figures, including replication kinetics copy numbers and plaque titres, are provided with the paper. The MATLAB code used to construct the graph representations, apply the connector weighting functions, compute eigenvector centrality and connectivity, and generate the clustering in Figure 1, together with the scripts used to process cryo-OrbiSIMS peak lists into per-residue assignment frequencies, z-scores and Wasserstein distances and to convert them into pseudo-energy restraints, is archived at Zenodo under DOI 10.5281/zenodo.10960751. All third-party software used is publicly available: ViennaRNA v2.6.4, pKiss, IPknot++, RNAstructure v6.4 (SHAPEKnots and ProbKnot), bpRNA-align, TopoStats and IonToF SurfaceLab 7. Analyses were run in MATLAB 2024a. Any further information is available from the corresponding author on reasonable request.

