## Supplementary Information for "Graph-based comparison of flavivirus 3′-UTR structures identifies a reorganised topology in a neurological dengue isolate"

*Address for correspondence: a.n.borkar@liverpool.ac.uk

**Supplementary Information 1:** Schematic representation of flavivirus 3’-UTR structure and unified pseudoknot equivalence framework used in this study for comparison. Structurally homologous and architecturally equivalent pseudoknot elements are indicated. Because pseudoknots are conventionally numbered by their order of occurrence within an individual genome, which prevents direct comparison between viruses with different element complements, pseudoknots were instead assigned according to structural homology using the uniform labelling scheme introduced in this study (accompanying table). PK1–PK9 therefore denote equivalent architectural positions across all flaviviruses analysed, irrespective of their order of occurrence.

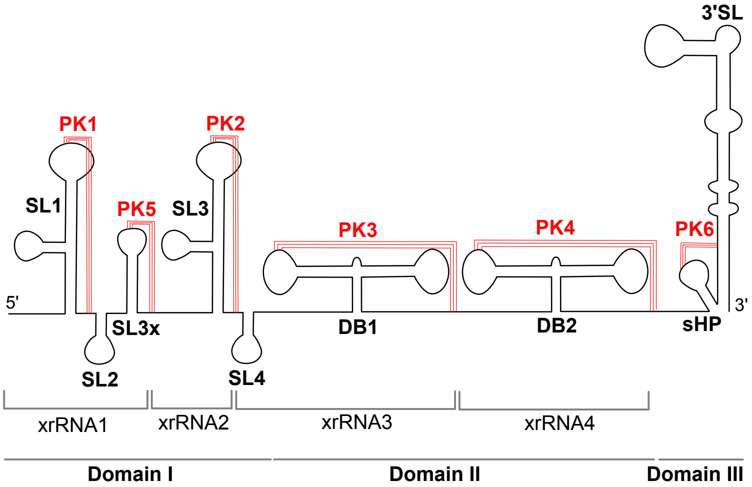


| Pseudoknot element | Label |
| --- | --- |
| Branched SL1 | PK1 |
| Branched SL2 | PK2 |
| DB1 | PK3 |
| DB2 | PK4 |
| SL3x (between SL1 and SL2) | PK5 |
| sHP | PK6 |
| Any additional 5’ SL | PK7 |
| SL instead of DB1 | PK8 |
| SL instead of DB2 | PK9 |

**Supplementary Information 2:** Graph representations of some flavivirus 3’-UTRs. Nodes represent contiguous stem-containing segments and pseudoknots; edges represent the bulges, internal loops, multiloops, hairpin loops and external loops connecting them. Node diameter is proportional to eigenvector centrality, min–max rescaled within each graph, and node colour indicates node strength (colour bar). Because both are scaled within individual graphs, node size and colour are comparable between elements of the same 3′-UTR but not between viruses. DENV2, dengue serotype 2; JEV, Japanese encephalitis virus, TBEV, tick-borne encephalitis virus, ZIKV, Zika virus.

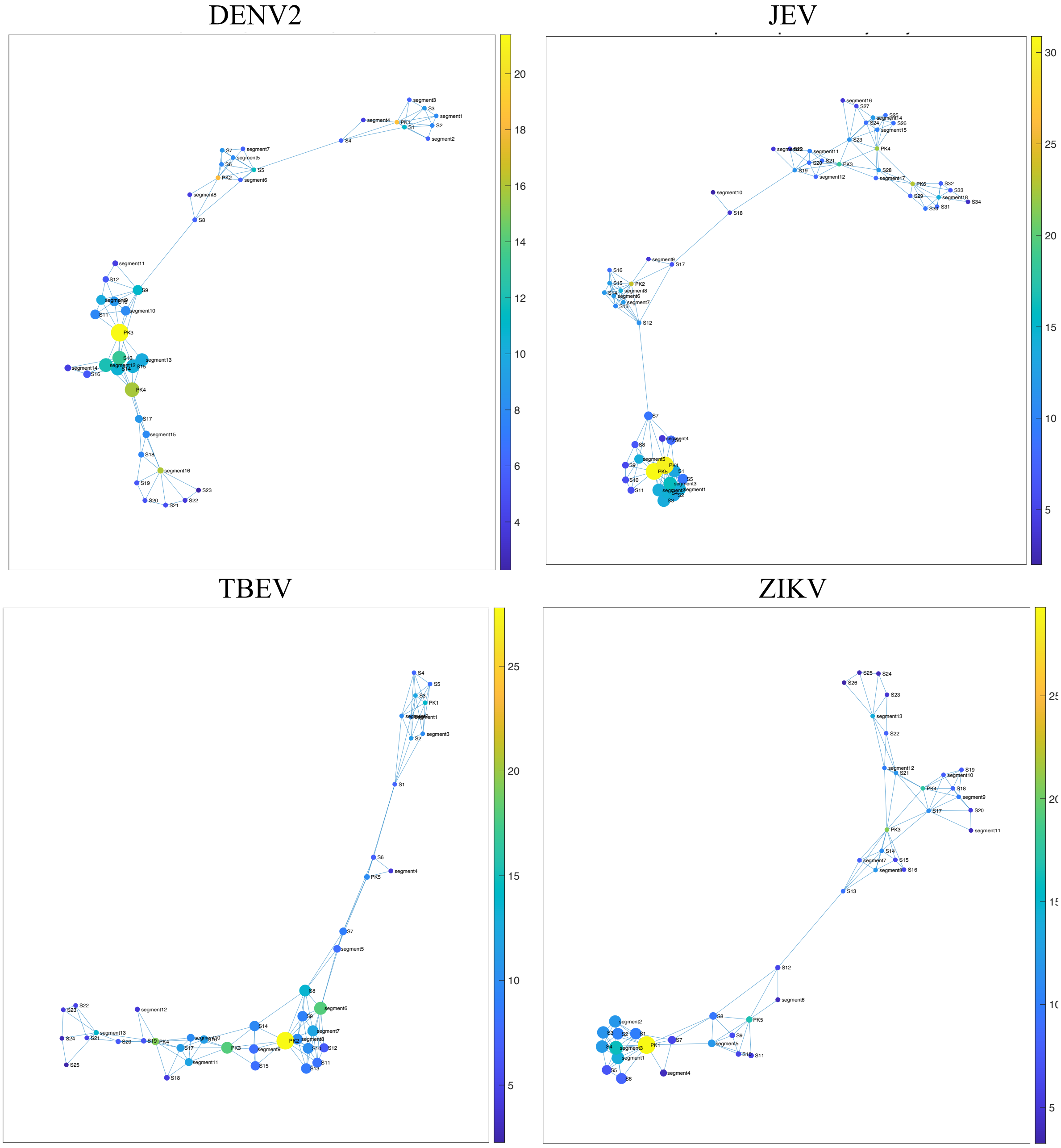

**Supplementary Information 3:** Summary of the 24 representative orthoflavivirus 3’-UTRs analysed in this work.

| Complex | Virus name | Abbreviation | Strain / Isolate | GenBank ID |
| --- | --- | --- | --- | --- |
| Tick-borne encephalitis (TBE) complex | Alkhumra hemorrhagic fever virus | AHFV | 200201034 | JF416950.1 |
| Japanese encephalitis (JE) complex | Alfuy virus | ALFV | MRM3929 | AY898809.1 |
| Ntaya complex | Bagaza virus | BAGV | DakAr B209 | NC_012534.1 |
| Dengue complex | Dengue virus type 1 | DENV1 | NIID02-20 | AB178040.1 |
| Dengue complex | Dengue virus type 2 | DENV2 | New Guinea C | NC_001474.2 |
| Dengue complex | Dengue virus type 3 | DENV3 | D3/H/IMTSSA-SRI/2000/1266 | NC_001475.2 |
| Dengue complex | Dengue virus type 4 | DENV4 | 814669 | AF326573.1 |
| Aroa group | Iguape virus | IGUV | SPAn 71686 | AY632538.4 |
| Japanese encephalitis (JE) complex | Japanese encephalitis virus | JEV | JaOArS982 | NC_001437.1 |
| Kedougou group | Kedougou virus | KEDV | DakAar D1470 | NC_012533.1 |
| Kokobera complex | Kokobera virus | KOKV | MRM 32 | NC_009029.2 |
| Japanese encephalitis (JE) complex | Kunjin virus | KUNV | MRM61C | AY274504.1 |
| Tick-borne encephalitis (TBE) complex | Langat virus | LGTV | TP21 | AF253419.1 |
| Tick-borne encephalitis (TBE) complex | Louping ill virus | LIV | 369/T2 | NC_001809.1 |
| Japanese encephalitis (JE) complex | Murray valley encephalitis virus | MVEV | MVE-1-51 | NC_000943.1 |
| Tick-borne encephalitis (TBE) complex | Powassan virus | POWV | LB | L06436.1 |

| | | | | |
|---|---|---|---|---|
| Ntaya group | Rocio virus | ROCV | SPH 34675 | AY632542.4 |
| Yellow fever group | Sepik virus | SEPV | MK7148 | NC_008719.1 |
| Japanese encephalitis (JE) complex | Saint Louis encephalitis virus | SLEV | Kern217 | NC_007580.2 |
| Tick-borne encephalitis (TBE) complex | Tick-borne encephalitis virus | TBEV | Vasilchenko | AF069066.1 |
| Japanese encephalitis (JE) complex | Usutu virus | USUV | Vienna 2001 | NC_006551.1 |
| Japanese encephalitis (JE) complex | West nile virus lineage I | WNV | NY99 | NC_009942.1 |
| Yellow fever group | Yellow fever virus | YFV | 17D | X03700.1 |
| Spondweni complex | Zika virus | ZIKV | MR 766 | NC_012532.1 |
| Dengue complex | Dengue virus type 2 | DENV2-Serum | CNS36 serum isolate | JX649147 |
| Dengue complex | Dengue virus type 2 | DENV2-CSF | CNS36 CSF isolate | JX649148 |

**Supplementary Information 4:** Summary of the five nucleotide substitutions identified between the paired isolates relative to the DENV2 New Guinea C reference sequence. Three substitutions are synonymous coding changes, whereas two adjacent substitutions occur within the 3′-UTR PK2 region.

| Nucleotide position[1] | Gene | Serum isolate | CSF isolate |
| --- | --- | --- | --- |
| 5460 | NS3 | C | U |
| 5730 | NS3 | C | U |
| 7518 | NS4B | C | U |
| 10426 | -* | C | G |
| 10427 | -* | U | C |

[1]DENV-2 New Guinea C strain used as reference

**Supplementary Information 5:** Base-pairing probabilities predicted between the serum (magenta) and CSF (green) isolate sequences in the canonical PK2 forming residues: region 10404 – 10407 and region 10424 – 10428. The CSF isolate contains two nucleotide mutations in latter: 10426-CU-10427 is substituted with 10426-GC-10427. The analysis indicates that residues around the mutation are predicted to have higher base pairing probability in the CSF isolate. However, is it not likely for stabilising the PK2, as residues in the region 10404 –10407 have remarkably decreased base pairing probability in the CSF isolate. Thus, canonical PK2 is likely weakened or lost in the CSF isolate.

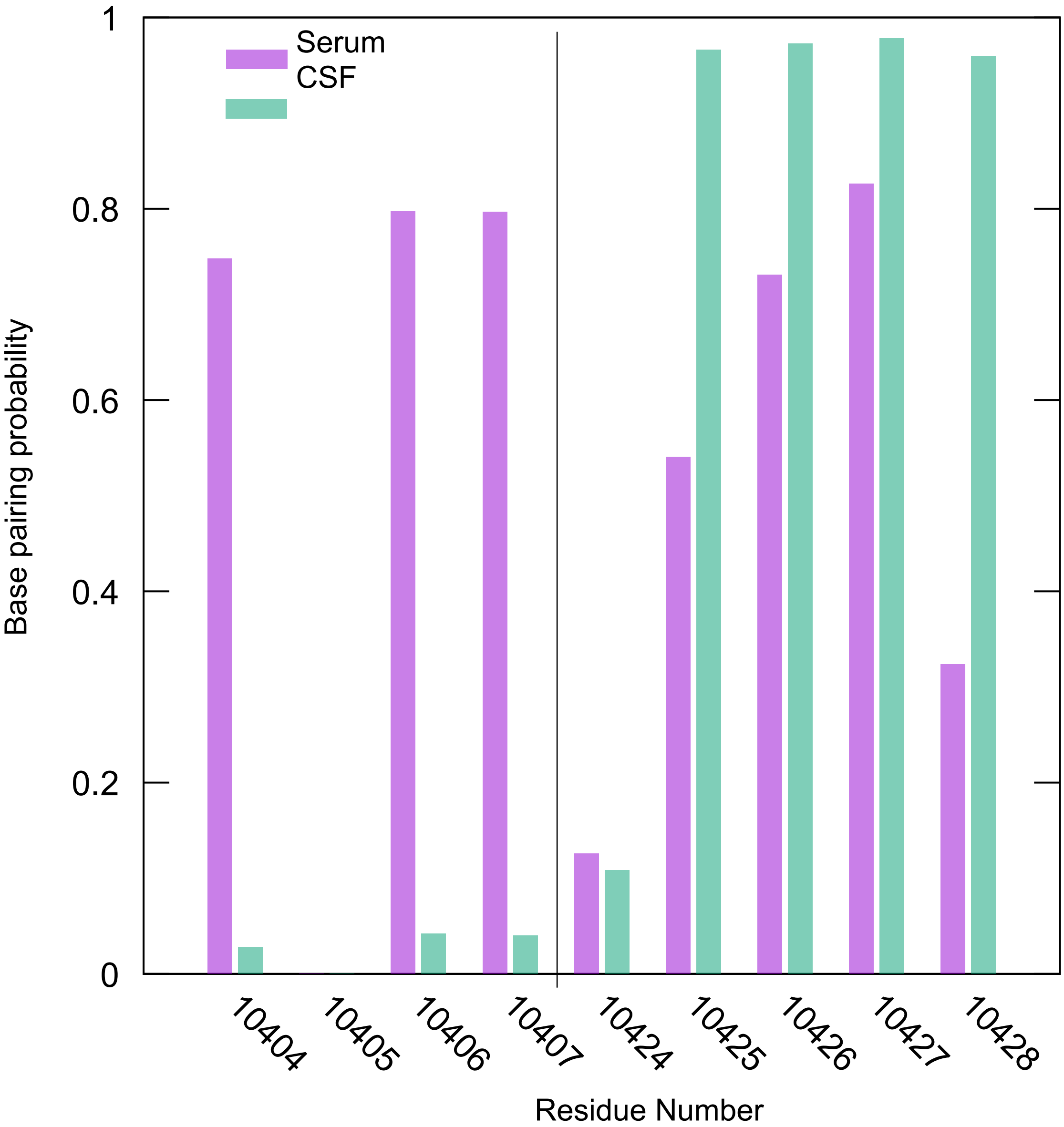

**Supplementary Information 6:** Pseudoknot prediction in a 52-nucleotide window spanning SL3 and SL4 in the 3’ UTR of DENV2 using RNAPKplex (ViennaRNA package). The prediction indicates presence of a pseudoknot interaction (indicated by [ ]) between sequence GAGC and GCUC which correspond to residues 10404 – 10407 and 10425 – 10428 in the full-length sequence known to canonically form PK2. This is absent in the CSF isolate prediction.

```
>Serum Isolate
AGGCCAUCACAAAUGCCACAGCUUGAGCAAACUGUGCAGCCUGUAGCUCCAC
((((.........(((.((((.(([[[[.)))))))))))))...]]]]...

>CSF Isolate
AGGCCAUCACAAAUGCCACAGCUUGAGCAAACUGUGCAGCCUGUAGGCCCAC
.((((...(((..(((.((((.((.....)))))))))...))).))))...
```

**Supplementary Information 7:** Predicted presence or absence of a PK2-equivalent pseudoknot for each naturally occurring sequence variant identified within the 10424-10428 region of the DENV2 3′-UTR, assessed independently by four algorithms: RNAPKplex and pKiss (energy-based dynamic programming with explicit pseudoknot penalties), IPknot++ (probabilistic information combined with integer programming) and ProbKnot (ensemble-supported pairing probabilities). RNAPKplex (ViennaRNA package) was run with an energy bonus parameter (-e) of 2.5. In this setting, pseudoknotted base pairs incur a +2.5 $kcal·mol^{-1}$ penalty relative to nested pairs, corresponding to ~4 kBT at 37 °C. This is a commonly used threshold for distinguishing between competing RNA secondary structures and ensures that only pseudoknots with substantial stabilising interactions are predicted, while minimising false positives from marginally stable crossings. pKiss implements dynamic programming algorithms to detect H-type pseudoknots within user-defined sequence windows. We ran pKiss in local folding mode, which restricts folding to sub-sequences and is particularly suited for identifying structured elements such as stem–loops and pseudoknots embedded within larger RNAs. Thermodynamic scoring was based on the standard Turner nearest-neighbour energy model, with results cross-validated against the Andronescu reparameterisation, which yielded no qualitative differences in predicted structures. IPknot++ combines maximum expected accuracy (MEA) folding with integer programming to identify pseudoknotted structures and iteratively refines the predicted structure to maximise overall pairing confidence while allowing H-type pseudoknots. ProbKnot (part of RNAstructure v6.4), constructs pseudoknot structures by iteratively selecting the highest-probability base pairs from a partition function-derived pairing probability matrix. ProbKnot does not perform free energy minimisation for the pseudoknot itself but relies on probabilistic support for each predicted base pair, providing an ensemble-weighted consensus view of pseudoknot interactions. For all algorithms, predicted structures were returned as dot–bracket notations. These outputs were compared across isolates and sequence variants to assess the presence of the PK2 pseudoknot interaction. Y, pseudoknot predicted; N, pseudoknot disrupted or replaced by nested loops. One representative GenBank accession is given per variant. Nearly all variants are predicted to retain a PK2-equivalent pseudoknot by at least three of the four algorithms, indicating that loss of canonical PK2 architecture is uncommon among naturally occurring DENV2 variants. Only two variants are predicted to lack the pseudoknot by all four algorithms: CNS36-CSF (AGGCC; JX649148) and AGCAC (AF204178). Both have been reported to be neurovirulent.(1, 2).

| Variant | Indicative Accession | RNAPKplex | pKiss | IPKnot | ProbKnot | Remarks |
| --- | --- | --- | --- | --- | --- | --- |
| AGCUC | JX649147 (CNS36-serum) | Y | Y | Y | Y | |
| AG**GC**C | JX649148 (CNS36-CSF) | N | N | N | N | Neurovirulent |
| CGCUC | AF169679 | Y | Y | Y | Y | |
| AGCAC | AF204178 | N | N | N | N | Neurovirulent |
| GGCUC | KC762668 | Y | Y | Y | N | |
| AACUC | DQ181798 | Y | Y | Y | Y | |
| AUCUC | KY427084 | N | Y | Y | Y | |
| ACCUC | EU081180 | Y | Y | Y | Y | |
| AGCUU | AY037116 | Y | Y | Y | Y | |
| AGCUA | GQ398259 | Y | Y | Y | N | |
| UACUC | JQ045673 | Y | Y | Y | Y | |
| AAACC | U61248 | Y | Y | Y | Y | |
| –GGCAC | OQ652965 | Y | N | N | N | |

**Supplementary Information 8:** AFM characterisation of serum and CSF derived 3’-UTR. Representative AFM topographies for (a) serum and (b) CSF full-length 3’-UTRs. (c) Example analysis workflow implemented in TopoStats, showing the raw AFM topography, the mask generated for particle detection, and the resulting skeletonised trace from which contour length is measured. (d,e) Distribution of total branch lengths and max ferret measured for individual RNA molecules. The CSF-derived 3′-UTR exhibits a significantly longer branch length than the serum-derived 3′-UTR. Distributions were assessed for normality by Shapiro-Wilk test; because the serum-derived distribution departed significantly from normality ($W = 0.937$, $P = 7.8 \times 10^{-5}$), group differences were tested by two-sided Mann–Whitney U test, with Welch's t-test reported as a parametric comparison. Contour lengths modelled for the SL3′ and PK2′ architectures predict 1.19-fold and 1.25-fold extensions respectively, both compatible with the measured value; contour length therefore establishes that the CSF 3′-UTR adopts an extended architecture but does not discriminate between the two candidate conformations.

(a) serum isolate 3’-UTR

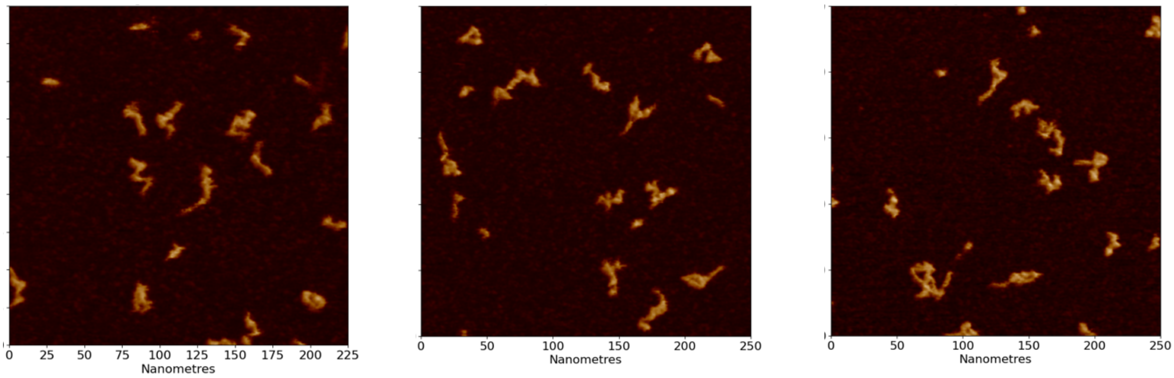


(b) CSF isolate 3’-UTR

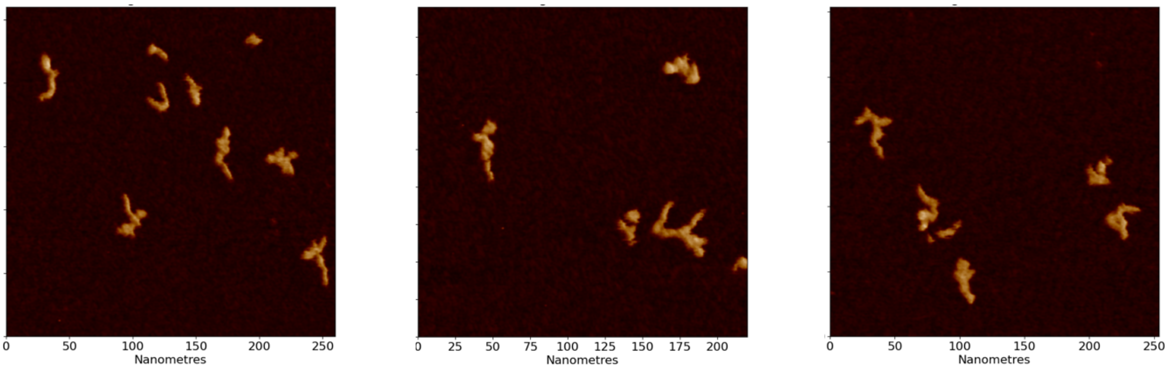

(c)

AFM Topography

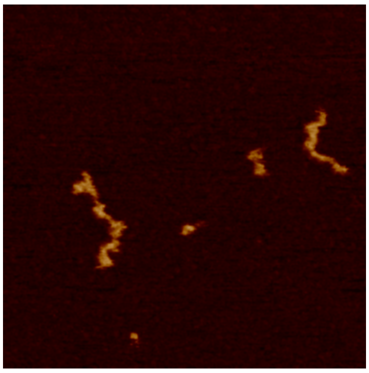

Masking

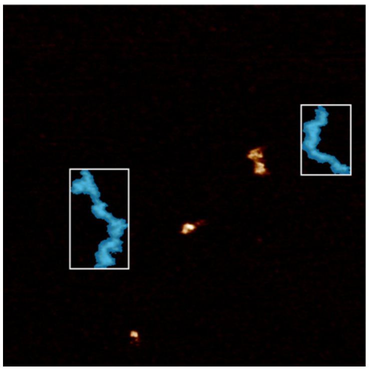

Tracing

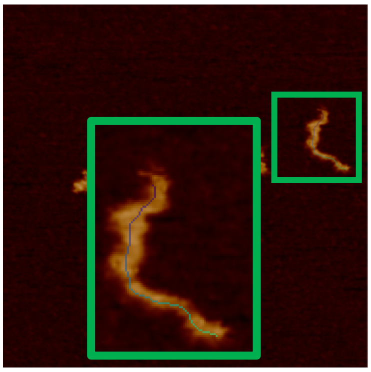

(d)

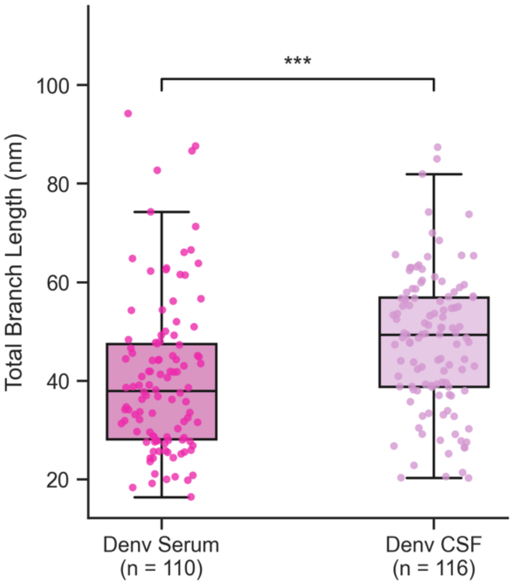


*Denv Serum: 40.4 ± 16 nm*
*Denv CSF: 48 ± 14 nm*
*P value (Welch test): 1.75e-04*

(e)

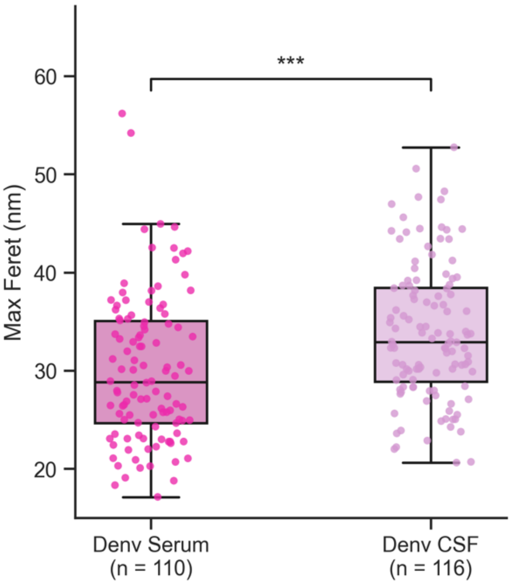


*Denv Serum: 30.1 ± 7.5 nm*
*Denv CSF: 33.8 ± 7 nm*
*P value (Welch test): 1.20e-04*

**Supplementary Information 9:** Replication kinetics of the CNS36-serum and CNS36-CSF isolates in primary human meningeal cells, with mock-infected cells as a negative control and the JEV strain VNCNS678 as a positive control for flavivirus replication under identical conditions. Viral RNA was quantified by one-step quantitative RT-PCR at the indicated times post-infection. Neither CNS36 isolate replicated detectably in meningeal cells, whereas JEV VNCNS678 replicated efficiently, confirming that the cells were viable and permissive to flavivirus infection and that the absence of DENV2 replication reflects cellular restriction rather than a failure of the assay. Data are mean ± s.d. of n = 3 biological replicates.

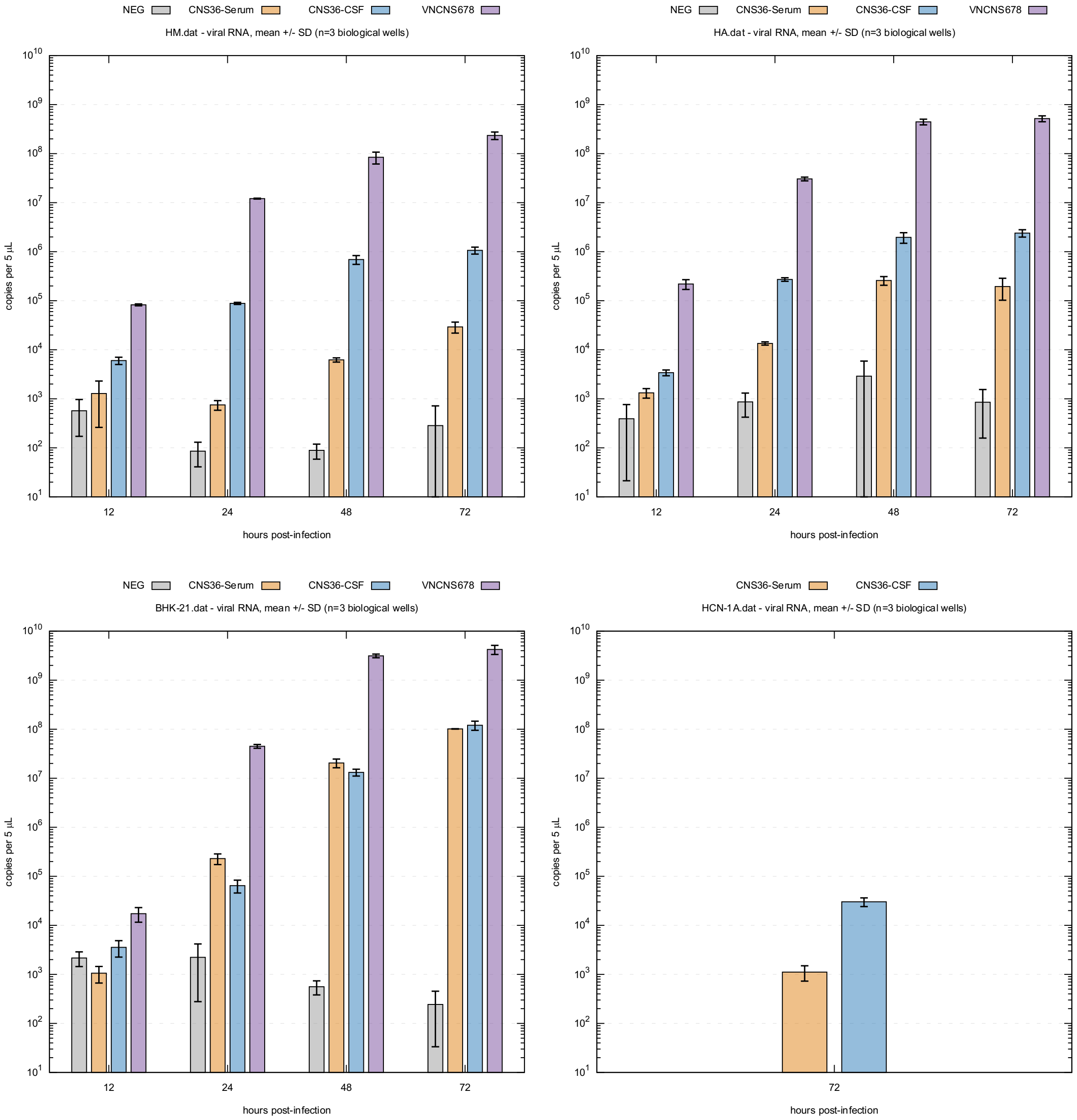

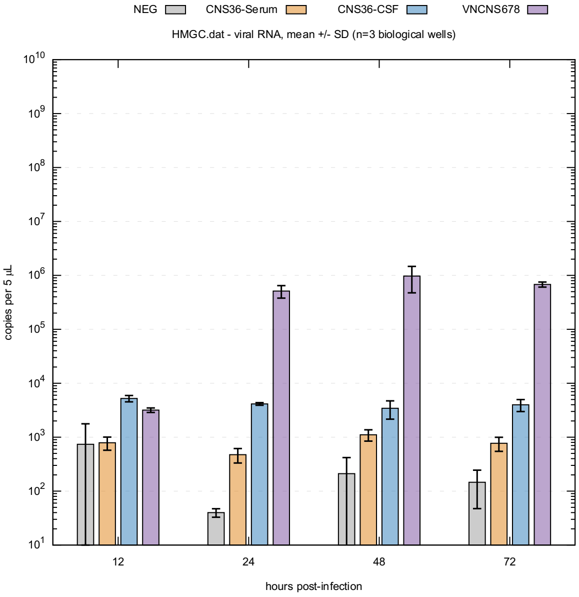

NEG
CNS36-Serum
CNS36-CSF
VNCNS678
HMGC.dat - viral RNA, mean +/- SD (n=3 biological wells)
copies per 5 μL
$10^{10}$
$10^9$
$10^8$
$10^7$
$10^6$
$10^5$
$10^4$
$10^3$
$10^2$
$10^1$
12
24
48
72
hours post-infection

**Supplementary Information 10:** Definitions of secondary-structure elements and labels used by bpRNA-align during conversion of flavivirus 3′-UTR structures into graph representations.

| Structural Element | Label |
| --- | --- |
| stems | S |
| groups of stems | segments |
| hairpin | H |
| bulge | B |
| internal loop | I |
| multiloop | M |
| external loop | E |
| noncanonical base pairs | NCBP |
| pseudoknot | PK |

**Supplementary Information 11:** Connector weight functions were defined heuristically to distinguish different classes of structural connectors within the graph representation. The weighting scheme was designed to provide a biologically informed representation of architectural connectivity rather than thermodynamics of RNA folding.

(a) For hairpin loops, edge weights were assigned using a Gaussian function:

$$w_H = 1.8 * e^{(-(L-5)^2)}/(2 * \sigma^2), \text{ where } \sigma = 4$$

where $L$ is loop length in nucleotides. This function assigns maximal weights to intermediate-length hairpins and progressively lower weights to shorter and longer loops.

(b) Bulges were weighted using:

$$w_B = 0.8/(1 + 0.3 * L)$$

which produces a monotonic decrease in edge weight with increasing bulge length.

(c) Internal loops were weighted as:

$$w_I = 1.0/(1 + 0.2 * L)$$

resulting in a weaker length penalty than that applied to bulges.

(d) Multiloops were weighted as:

$$w_M = 1.0/(1 + 0.1 * L)$$

and external loops as:

$$w_E = 1.2/(1 + 0.1 * L)$$

thereby assigning relatively greater connectivity to larger branching structures while still penalising increasing connector length.

(e) Terminal connectors were assigned a constant weight of:

$$w_{end} = 0.5$$

reflecting their reduced contribution to overall graph connectivity.

**Supplementary Information 12: Sensitivity of flavivirus clustering to graph edge-weight assignment.** Comparison of clustering patterns obtained using unit weights, randomised weights and heuristic biologically informed weighting functions. Major topology groupings are preserved across weighting schemes, indicating that clustering is driven primarily by graph architecture rather than numerical edge weights.

Unit weight

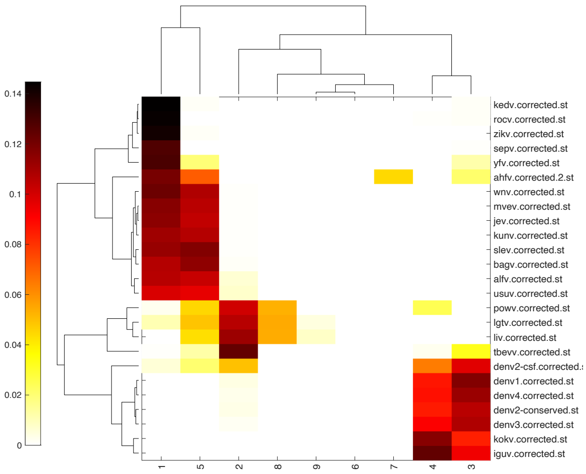


Random weights

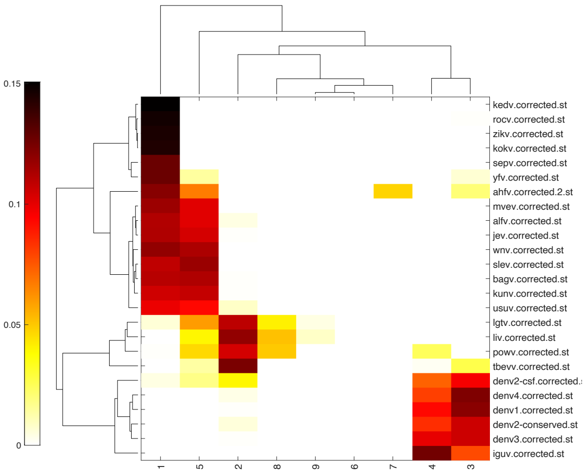


Heuristic weights

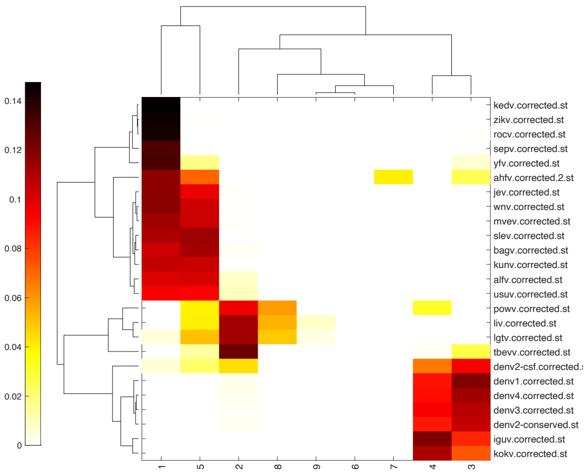

**Supplementary information 12: Oligonucleotide primers used in PCR and sequencing.** Primers for amplification and sequencing of the CNS36 isolates were based on previously published primer sequences (Leitmeyer et al., 1999) with modifications to improve specificity for the CNS36 isolates. The primers and probes for determining replication kinetics were taken from Pyke et al. (2004) for Japanese encephalitis virus (JE) and from Houng et al. (2001) for dengue serotype 2 (D2) with modification of the forward primer to include degenerate bases.

| Primer | Sequence (5′→3′) | Annealing temperature (ºC) | Amplicon size (base pairs) |
| --- | --- | --- | --- |
| D2-11s | CTACGTGGACCGACAAAGACAG | 55.0 | 652 |
| D2-662a | GGTACACGTCCCATAAGTTA | | |
| D2-618s | ACCAGAAGACATAGATTGTTGGTGC | 61.0 | 1961 |
| D2-2578a | TTACTGAGCGGATTCCACAAATGCC | | |
| D2-2351s | GCACCTCACTGTCTGTGTCA | 52.2 | 1287 |
| D2-3637a | CCAGGTCTCTAAAGGACAT | | |
| D2-3501s | TTCACTAGGAGTCTTAGGAA | 52.1 | 1208 |
| D2-4708a | TCCCTCTATGCATCAGAA | | |
| D2-4653s | AACATTCCATACAATGTGGCACGTCAC | 56.0 | 1181 |
| D2-5833a | CGCCATCTGTTAGTATAACTGGTTT | | |
| D2-5750s | TTTCAGAAATGGGTGC | 51.9 | 897 |
| D2-6646a | CCGTGATTATGCAGCA | | |
| D2-6551s | CACTCCTGGCTACAGTCA | 51.8 | 911 |
| D2-7461a | AAACCTCCCTGGATTAC | | |
| D2-7375s | ATGAGGACTACATGGGCTCTGTGTGAGGC | 59.3 | 1178 |
| D2-8552a | AGCAGTCTGACCACTCCGTTCACCATG | | |
| D2-8509s | ACTGGATCAGCATCATCCATGGTGAACGG | 59.9 | 1499 |
| D2-10007a | CAGACTGTCAGCATGTCTTCCGTCGTCAT | | |
| **JEV quantitative PCR** | | | |
| JE-10224s | ATCTGGTGYGGYAGTCTCA | 60.0 | 63 |
| JE-10286a | CGCGTAGATGTTCTCAGCCC | | |
| JE probe | FAM CGGAACGCGATCCAGGGCAA TAMRA | | |
| **Dengue-2 quantitative PCR** | | | |
| D2-10549s | AAGGYGAGATGAAGCTGTAGTCTC | 60.0 | 152 |
| D2-10700a | CATTCCATTTTCTGGCGTTCT | | |
| D2 probe | FAM CTGTCTCCTCAGCATCATTCCAGGCA TAMRA | | |


Houng HH, Hritz D, Kanesathasan N. (2000) Quantitative detection of dengue 2 virus using fluorogenic RT-PCR based on 3'-noncoding sequence. J Virol Methods. 86:1-11

Leitmeyer KC, Vaughn DW, Watts DM, Salas R, Villalobos I, de Chacon, Ramos C, Rico-Hesse R. (1999) Dengue virus structural differences that correlate with pathogenesis. J Virol. 73:4738-47.

Pyke AT, Smith IL, van den Hurk AF, Northill JA, Chuan TF, Westacott AJ, Smith GA. (2004) Detection of Australasian Flavivirus encephalitic viruses using rapid fluorogenic TaqMan RT-PCR assays. J Virol Methods. 117:161-7.
